# Updated GTEx resource expands the catalog of lncRNA QTLs across human tissues

**DOI:** 10.64898/2026.11.29.770051

**Authors:** Kathryn A. Lawrence, Daniel Nachun, Ronit Jain, Evin M. Padhi, Tamara Perteghella, Fabien Degalez, Sébastien Auber, François Aguet, Jesse Engreitz, Roderic Guigó, Kristin G. Ardlie, Stephen B. Montgomery

## Abstract

Maps of tissue-specific gene expression and regulation have transformed our understanding of human complex traits and disease, yet the functional landscape of long non-coding RNAs (lncRNAs), which dominate recent annotation expansions, remains largely unmapped. We present GTEx v11, which requantifies adult GTEx data with GENCODE v47 to add ∼17,000 lncRNA genes. Nearly all newly annotated lncRNAs (95.5%) are expressed above intergenic background in at least one tissue; the update adds 9,354 lncRNA eGenes and 2,502 lncRNA sGenes. Comparisons with pediatric dGTEx and non-human primate (NHP-dGTEx) data identify 613 newly annotated lncRNAs with conserved, tissue-specific expression, and show that lncRNAs active during development are strongly enriched for trait associations. Across complex traits, 726 newly annotated lncRNAs colocalize with disease loci, including 69 where a lncRNA is the sole candidate driver gene. GTEx v11 provides an expanded cross-species, developmental reference nominating non-coding transcripts as functional candidates for human genetics and disease biology.

## Introduction

Gene expression and splicing measured across human tissues have informed the molecular mechanisms of diverse traits and diseases, revealing how genetic variation shapes gene regulation across the body.^1,2^ These insights depend on the gene annotation used to quantify expression, which continues to change as efforts to annotate the genome and transcriptome progress.^3,4^ As annotations are updated, the genes detected as genetically regulated or linked to traits can change substantially.^5^ The largest recent annotation changes have been to long non-coding RNAs (lncRNAs), reflecting the unexpectedly widespread transcription of the non-coding genome.^4,6^ lncRNAs are a heterogeneous biotype defined largely by the absence of protein-coding potential, although some lncRNAs contain small or non-canonical open reading frames.^7,8^ Using targeted long-read sequencing, GENCODE v47 nearly doubled the number of annotated human lncRNA genes and more than tripled the number of annotated lncRNA transcripts relative to GENCODE v39, used in GTEx v10.^4^ This expanded set of loci provides new opportunities to identify lncRNAs that contribute to genome function and human phenotypes, and to assess how incomplete annotation has limited the interpretation of existing regulatory maps.

While tens of thousands of lncRNA genes are annotated, systematically characterizing lncRNAs *in vivo* and linking them to human phenotypes remains challenging.^9–13^ Further, the degree to which lncRNAs as a category are relevant to human phenotypes is contested. One view holds that most lncRNA expression reflects transcriptional noise, with the relatively few well-characterized and functional lncRNA loci being exceptions.^14,15^ Alternatively, lncRNA function may be underdetected, because it can be specific to particular cell types,^16,17^ developmental stages^18^ or conditions,^19,20^ and because current assays and sequence conservation are limited proxies for functional importance.^9,21^ Supporting this, lncRNA loci have been found to be required for development and viability in mouse knockout models,^22,23^ and for cellular fitness in genome-scale perturbation screens, often in a cell-type-specific manner.^16,24^

Human population genetics offers a powerful framework to address this debate at scale, since genetic variants that modulate lncRNA expression or splicing to alter complex traits can directly nominate functional non-coding loci *in vivo* without requiring prior mechanistic knowledge.^25^ Here, we present GTEx release v11, which requantifies the adult multi-tissue GTEx atlas against GENCODE v47 and harmonizes it with the newly available companion developmental and non-human primate transcriptomes (dGTEx, NHP-dGTEx).^26^ The update expands the human regulatory catalog by 9,354 lncRNA eGenes and 2,502 lncRNA sGenes. Colocalizing these QTLs with GWAS loci nominates 726 newly annotated lncRNAs as candidate trait-relevant genes. We show that trait-associated lncRNAs are enriched for developmental expression and conserved tissue-specific expression across primates. Further, we show that jointly modeling newly annotated lncRNAs with neighboring genes resolves additional regulatory colocalizations for previously annotated protein-coding genes.

## Results

### Expanding quantification of long non-coding RNA transcripts across tissues

GENCODE v47 annotates 191,106 long non-coding RNA (lncRNA) transcripts and 35,934 lncRNA genes, a 261% increase in transcripts and 91% increase in lncRNA genes compared to the GENCODE v39 annotation used in GTEx release v10 (Fig. 1a, Supplementary Fig. 1a). To quantify the transcription of this expanded catalog of lncRNAs across human tissues, we realigned and requantified 22,970 adult GTEx RNA-seq samples with GENCODE v47 for GTEx release v11. We conservatively classified 19,148 lncRNA genes as “existing lncRNAs” if any of their transcripts or exons were previously annotated, even if the gene had some new or modified transcripts or exons (Supplementary Fig. 1b). With this definition, we classified 16,786 lncRNA genes annotated in v47 and not v39 as “novel lncRNAs” (Fig. 1b). After realignment to v47, the median percentage of reads per sample aligning to lncRNA genes increased from 1.27% to 1.43% (median 141,689 additional reads per sample), with the increase driven mainly by reads aligning to novel lncRNA genes (Supplementary Fig. 1c,d). Most novel lncRNAs were intergenic with respect to protein-coding and pseudogene annotations (57%) and did not impact quantification of these genes (Fig. 1c, Supplementary Fig. 1e, Supplementary Fig. 2a,b). The remaining 43% overlapped existing genes, which can reduce quantification accuracy under the unstranded protocol used in GTEx.

**Figure 1.**
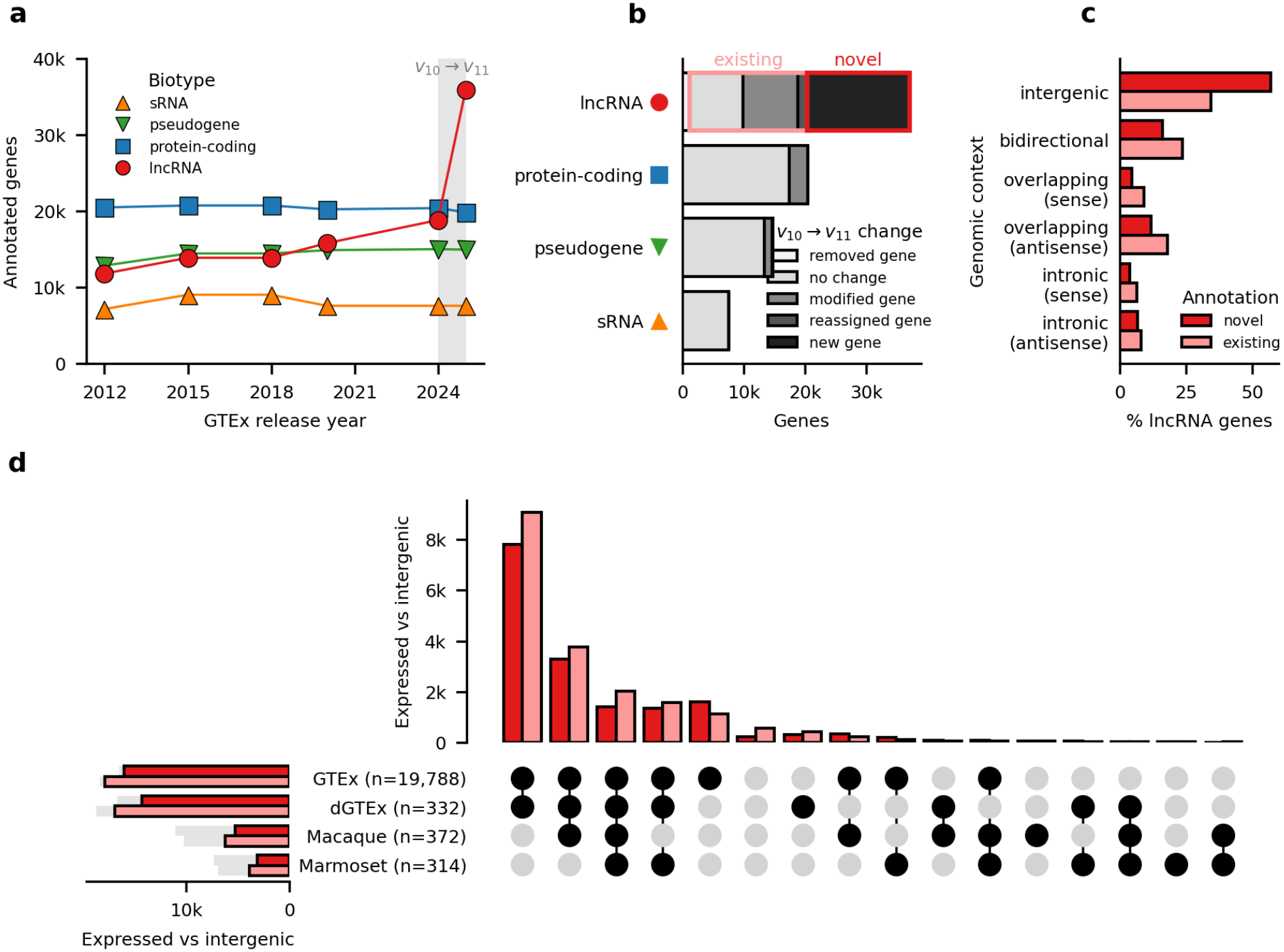
lncRNA quantification in GTEx and dGTEx. a. Number of genes annotated for each gene biotype in the GENCODE reference used by GTEx releases over time. Shaded area is the previous GTEx release (v10) to this release (v11). The number of annotated lncRNA genes increases by 17,123 from v10 to v11. This net increase differs from the 16,786 novel lncRNAs in (b) because lncRNA genes sharing any transcript or exon with the v10 annotation are conservatively classified as existing. b. Number of genes in each biotype in GENCODE v47 used by GTEx v11, colored by the degree of change to the gene or transcript model between v10 and v11. Colored bars highlight the categories “novel” lncRNA gene and "existing" lncRNA gene. c. Classification of novel and existing lncRNA genes based on their genomic context. The percentage of genes in each category for novel and existing lncRNAs is shown. Most novel lncRNAs are intergenic. d. In four datasets: adult GTEx v11, developmental GTEx (dGTEx), Marmoset NHP-dGTEx and Macaque NHP-dGTEx. Left: the number of novel and existing lncRNAs detected as expressed vs background at FDR 5%. Grey bars indicate the total number of annotated genes in the category for adult GTEx and dGTEx, and the number of annotated genes with orthologs for Macaque and Marmoset. Right: The number of novel and existing lncRNAs expressed vs background at FDR 5% in combinations of the four datasets. 1,403 novel lncRNAs are detected across all four datasets, indicating conserved expression across human development and primate evolution.

To assess the degree to which the expanded annotation reduced quantification accuracy for overlapping genes, we used the stranded data released as part of dGTEx. Using the stranded quantification as ground truth, we produced *in silico* unstranded dGTEx quantifications from the same reads with both GENCODE v39 and v47 annotations. Considering all genes jointly, quantification accuracy slightly decreased for v47 relative to v39 (v39 stranded-unstranded CCC = 0.995, v47 stranded-unstranded CCC = 0.980; Supplementary Fig. 2c,d). However, this loss of accuracy was not genome-wide but was concentrated in the subset of genes that newly became highly ambiguous (Supplementary Fig. 2e,f). This was also true for adult GTEx, where we found that genes with large quantification differences between GTEx v10 and GTEx v11 generally showed either annotation change, ambiguity change, or both (Supplementary Fig. 3).

To test whether newly annotated lncRNAs are transcribed above background rather than reflecting spurious transcription, we compared read counts within each gene to a length-matched local intergenic background (Supplementary Fig. 4). We applied this test cohort-wide and within each tissue with n ≥ 10 samples in four datasets: adult GTEx v11 (19,788 samples), dGTEx (332 samples), and lncRNA orthologs (Methods) in macaque (372 samples) and marmoset (314 samples). We defined a gene as expressed in a dataset if it was significant in the pooled-tissue analysis or in any eligible tissue. Overall, we detected significant (FDR 5%) expression for 16,554 (98.6%) novel and 18,579 (97.0%) existing lncRNA genes in at least one dataset (Fig. 1d). A subset of 1,403 novel and 2,016 existing lncRNAs were detected across all four datasets, indicating conserved expression across human development and primate evolution.

### Tissue-specificity of newly annotated lncRNAs

We next used the per-tissue expression calls in adult GTEx to quantify tissue-specific expression patterns of novel lncRNAs. While similar proportions of novel and existing lncRNAs were expressed when considering all tissues jointly (95.5% novel, 93.7% existing), a lower percentage of novel lncRNAs were expressed in any single tissue (median: novel 56.0%, existing 70.4%; Fig. 2a). Novel lncRNAs were significantly more likely to be classified as tissue-specific (τ > 0.85), even after controlling for expression level (OR = 2.39 versus existing lncRNAs, p < 10^-10^; Fig. 2b; Supplementary Fig. 5a,b). This was true across genomic contexts, with intergenic lncRNAs more tissue-specific than lncRNAs that overlapped protein-coding genes for both novel and existing lncRNAs (Supplementary Fig. 5c). Tissue-specific novel lncRNAs were most frequently expressed in testis or brain, with 34.2% (n = 3,319) testis-specific and 16.0% (n = 1,558) brain-specific (Fig. 2c; Supplementary Fig. 5d).

**Figure 2.**
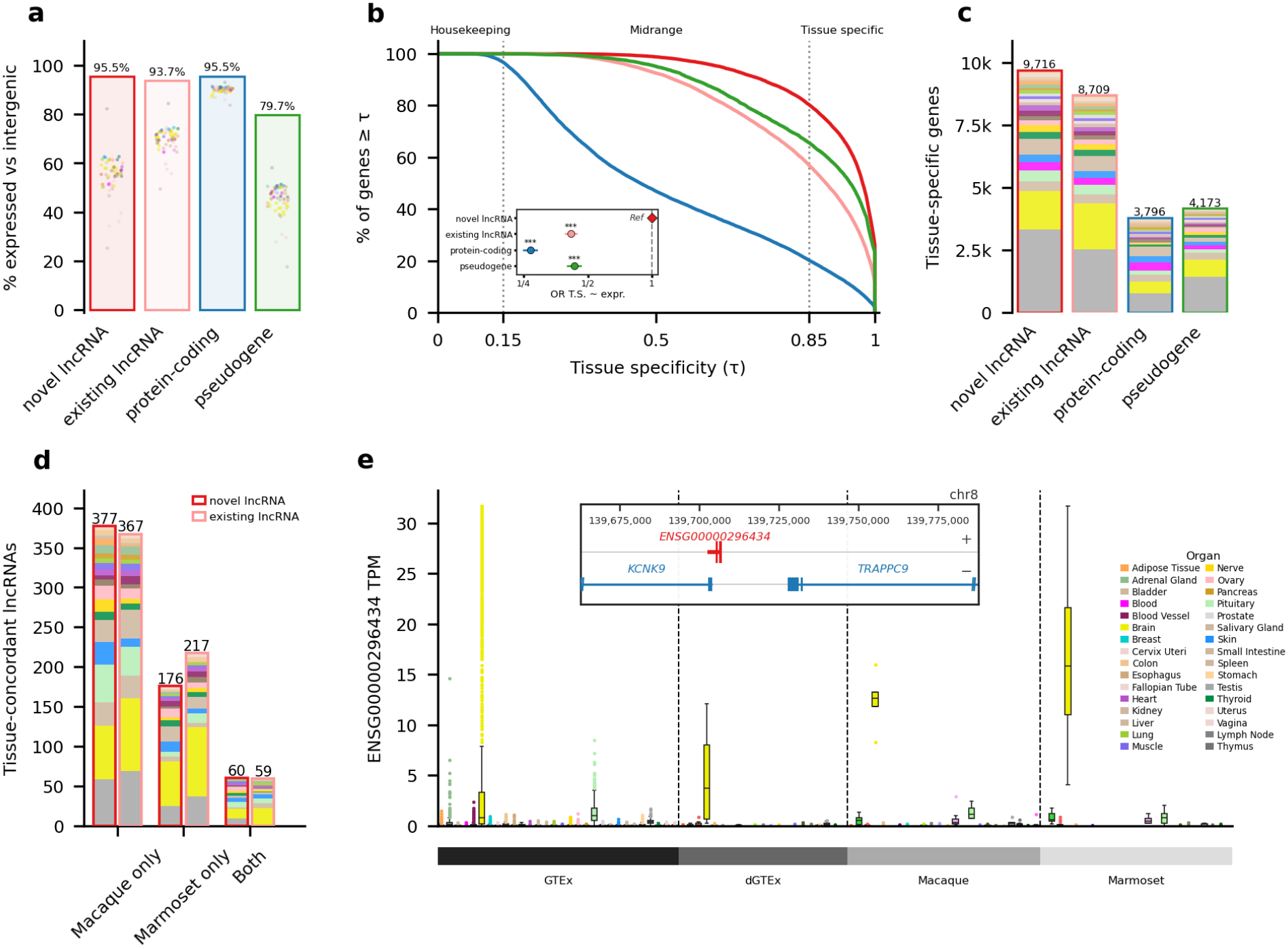
Tissue-specific expression of novel lncRNAs. a. In each gene biotype category, the percentage of genes expressed versus intergenic controls at FDR 5%. Each point is a tissue; outlined bars are genes expressed in any tissue or in pooled data. 95.5% of novel lncRNAs are detected in at least one tissue. b. Cumulative tissue-specificity index (τ) distributions for each biotype. Dotted lines mark housekeeping (τ = 0.15) and tissue-specific (τ = 0.85) cutoffs. Novel lncRNAs are more likely to be tissue-specific than the other biotypes. Inset: expression-adjusted odds of being tissue-specific (τ > 0.85) for existing lncRNAs, protein-coding genes, and pseudogenes versus novel lncRNAs, from logistic regression on tissue-specific status with novel lncRNA as the reference category and including expression as a covariate. Expression is included as log_10_(TPM + 1) where TPM is the maximum median tissue TPM. Points, logistic-regression odds ratios (ORs); error bars, 95% CIs; asterisks, two-sided Wald *p* (* *p* < 0.05; ** *p* < 0.01; *** *p* < 0.001). c. Counts of tissue-specific genes (τ > 0.85) in each biotype. Stacked bars are colored by the organ with the highest median expression. Testis-peak genes that remain tissue-specific after excluding testis are reassigned to their non-testis highest-expressed organ; genes that are tissue-specific only because of testis remain assigned to testis. d. Counts of tissue-specific novel and existing lncRNAs whose macaque and/or marmoset ortholog is expressed at FDR 5% vs intergenic control and peaks in the same organ as in human (tissue-concordant). Paired bars are novel versus existing lncRNAs; stacked bars are colored by organ. lncRNAs with this conserved peak organ across primates are tissue-concordant lncRNAs. e. Sample-level TPM of brain-specific novel lncRNA ENSG00000296434 (τ = 0.935) across tissue sites in GTEx, dGTEx, and NHP-dGTEx (macaque and marmoset). Box plots show median and interquartile range (IQR); whiskers, 1.5× IQR; points, outlier samples clipped at TPM = 6. Colors, tissue site/organ. Inset shows genomic context. Highest median expression is brain cerebellum in GTEx and brain sites in dGTEx / macaque / marmoset.

To determine whether these tissue-specific expression patterns are conserved across primates, we examined tissue-specific lncRNAs with macaque and/or marmoset orthologs in NHP-dGTEx and asked whether the most expressed organ was concordant across human, marmoset, and macaque, considering only organs sampled in both humans and the respective NHP. We classified lncRNAs with the same most-expressed organ in humans and one or both NHPs as tissue-concordant lncRNAs. In total, 613 novel and 643 existing lncRNAs were tissue-concordant in macaque and/or marmoset (Fig. 2d). As an example, tissue-concordant novel lncRNA ENSG00000296434 (τ = 0.935) was most highly expressed in brain across adult GTEx, dGTEx, macaque, and marmoset (Fig. 2e).

### Genetic regulation of novel lncRNA expression and splicing

We next investigated whether expression and splicing of novel lncRNA genes were affected by common genetic variation. In each of 50 GTEx tissues with sample size > 70, we mapped *cis*-expression QTLs (eQTLs) and *cis*-splicing QTLs (sQTLs). Overall, protein-coding eQTLs and sQTLs remained highly concordant between GTEx v10 and v11 (Storey π1=0.997 for eQTLs and 0.998 for sQTLs, Lin’s CCC of −log_10_ q = 0.996 for both eGenes and sGenes at FDR 5%), with few protein-coding e/sGene calls strongly discordant (52 eGenes and 51 sGenes with q < 0.01 in one release and q ≥ 0.05 in the other; Supplementary Fig. 6a,b). Strongly discordant protein-coding e/sGenes often coincided with changes to annotation or increased exonic ambiguity between releases (Supplementary Fig. 6c). Thus, the expanded lncRNA annotation had limited effect on QTL discovery for most protein-coding genes.

At an FDR of 5%, we mapped 9,354 additional lncRNA eGenes and 2,502 additional lncRNA sGenes (Fig. 3a,c). Novel lncRNAs were mapped as eGenes and sGenes less often than previously annotated lncRNAs (52% versus 73%, and 10% versus 26%). This difference was driven primarily by the lower expression, fewer tested introns, and fewer tissues tested that characterize novel lncRNAs (Supplementary Fig. 7a-e). Across lncRNAs, expression in human development and expression in non-human primates were each associated with increased odds of eGene mapping (dGTEx OR = 9.25; NHP OR = 1.57; Supplementary Fig. 7f), though after adjustment for ascertainment confounders the NHP association reversed direction (OR = 0.92, p = 0.03).

**Figure 3.**
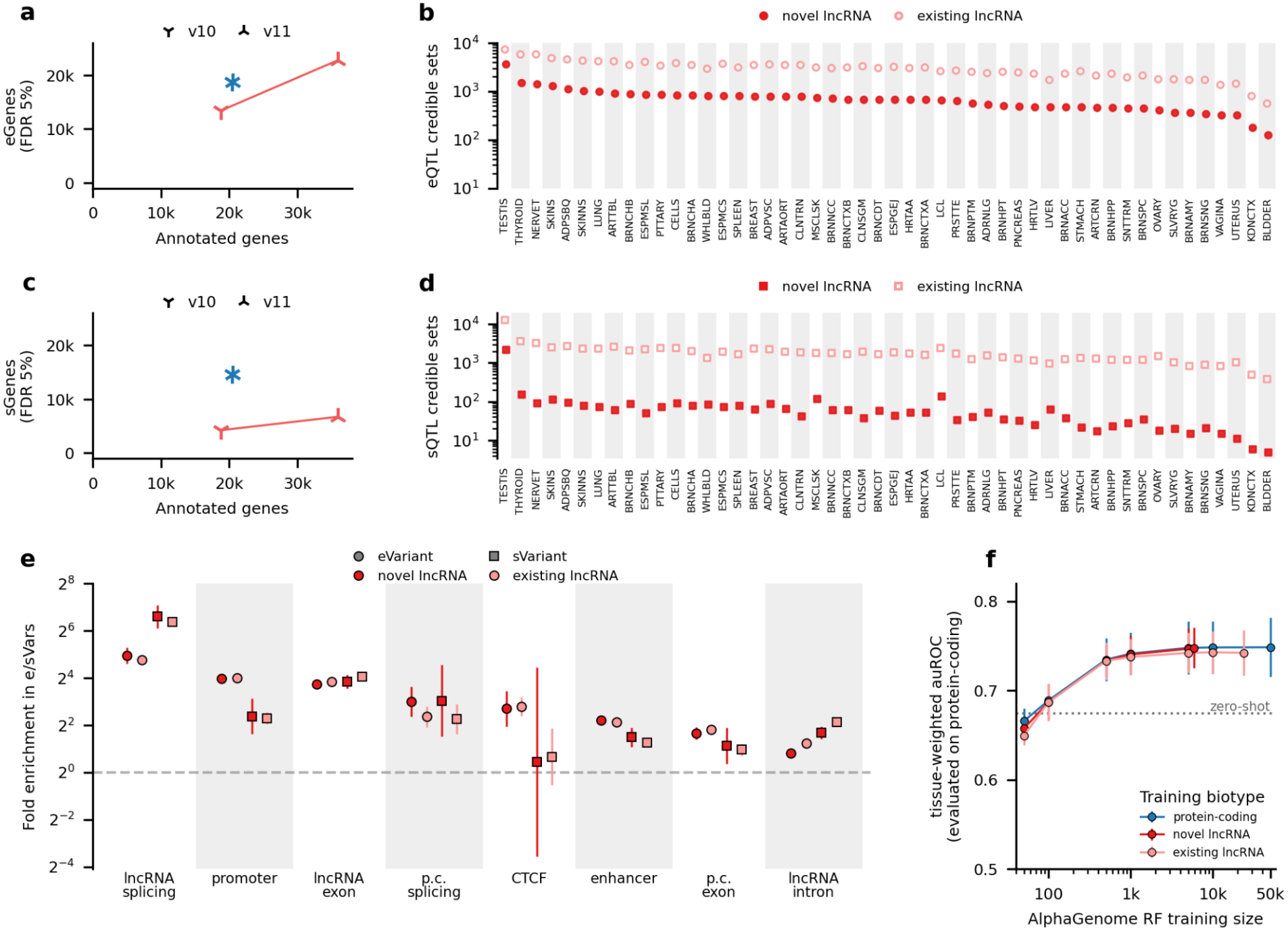
Genetic regulation of novel lncRNA expression and splicing. a. Number of annotated genes versus genes with a significant eQTL (eGenes) at 5% FDR, comparing the GENCODE annotations used by GTEx v10 and v11 for lncRNAs and protein-coding genes. Points are colored by biotype; marker style indicates annotation version (v10 vs v11), and lines connect the same biotype across versions. Updated annotation yields 9,354 additional lncRNA eGenes relative to v10. b. Number of SuSiE fine-mapping eQTL credible sets per tissue for novel lncRNAs (filled) and existing lncRNAs (hollow). Tissues are ordered by novel lncRNA eQTL credible-set count. Novel lncRNAs contribute a median of 682 eQTL credible sets per tissue. c. Same as (a) for sQTLs / sGenes. Updated annotation yields 2,502 additional lncRNA sGenes relative to v10. d. Same as (b) for sQTL credible sets (square markers). Novel lncRNAs contribute a median of 53 sQTL credible sets per tissue. e. Fold enrichment of lead fine-mapped QTL variants (posterior inclusion probability, PIP ≥ 0.9) within selected functional genomic annotations, shown for novel lncRNAs (filled) and existing lncRNAs (hollow) across eQTL (circles) and sQTL (squares) credible sets. Annotations: lncRNA splicing, protein-coding (p.c.) splicing, lncRNA exon, p.c. exon, promoter, lncRNA intron, CCCTC-binding factor (CTCF) binding sites, and enhancer. Error bars, 95% confidence intervals (CIs). Annotations are ordered by enrichment in novel lncRNA eQTLs. Novel and existing lncRNA QTLs are enriched in similar genomic features. f. Tissue-weighted area under the receiver-operating characteristic curve (auROC) for distinguishing fine-mapped eQTL variants from distance-matched controls on the protein-coding holdout, as a function of AlphaGenome random-forest (RF) training set size. Curves show models trained on protein-coding, novel lncRNA, or existing lncRNA labels; the dotted line indicates zero-shot AlphaGenome performance. Points, mean auROC across chromosome folds; error bars, fold-level 95% CIs. Models trained on lncRNA labels reach predictive performance comparable to protein-coding-trained models on the protein-coding holdout, indicating shared sequence features of fine-mapped eQTL variants across biotypes.

To identify the likely causal variant (or variants) underlying these QTL associations, we fine-mapped expression and splicing phenotypes in each tissue with SuSiE,^27,28^ an empirical Bayes method that can map multiple independent credible sets of likely causal variants underlying each QTL phenotype. We identified a median of 682 novel lncRNA eQTL credible sets and 53 novel lncRNA sQTL credible sets per tissue (Fig. 3b,d; Supplementary Fig. 8), with 16% of novel lncRNA expression phenotypes and 10% of splicing phenotypes mapping more than one credible set (Supplementary Fig. 9a,c). In 17% of cases for eQTLs and 18% of cases for sQTLs, SuSiE resolved a credible set with a single variant with posterior inclusion probability (PIP) ≥ 0.9 (Supplementary Fig. 9b,d), yielding a high-confidence set of 2,712 and 425 likely causal variants across all tissues driving novel lncRNA expression and splicing, respectively.

We used this set of high-confidence likely causal variants to investigate the molecular mechanisms underlying novel lncRNA e/sQTLs. Novel and previously annotated lncRNA lead variants showed broadly similar enrichment across categories including lncRNA exon, splice site, promoter, enhancer, and CTCF binding sites for eQTLs, and lncRNA exon, splice site, promoter, and enhancer for sQTLs. We also observed enrichment of lncRNA eQTLs and sQTLs at protein-coding splice sites (Fig. 3e, Supplementary Fig. 9e). This could indicate a regulatory role for lncRNAs in protein-coding splicing, but may also reflect a limitation of unstranded short-read sequencing, which cannot reliably distinguish non-canonical intron retention from the independent expression of an overlapping lncRNA.

### lncRNA eQTLs predict protein-coding eQTL causality from AlphaGenome scores

Sequence-to-function models such as AlphaGenome predict the effects of variants on molecular phenotypes, and fine-mapped QTLs provide labels both for evaluating these predictions and for training classifiers that use them as features.^29,30^ To assess whether the expanded v11 catalog provides useful labels, we followed AlphaGenome’s supervised approach, training random-forest classifiers on fixed AlphaGenome multimodal variant scores to distinguish high-confidence fine-mapped eQTL variants (PIP ≥ 0.9) from distance-matched controls (Methods). Relative to v10, v11 provided 14% more eQTL variant-gene-tissue sets (84,680 to 96,728), almost entirely from lncRNA eQTLs (24,017 to 36,250); protein-coding counts were essentially unchanged (60,663 to 60,478) (Supplementary Fig. 10a). As previously reported,^29^ random-forest models trained on multimodal AlphaGenome scores with eQTL labels substantially outperformed zero-shot prediction from the expression score alone (tissue-weighted ΔauROC = +0.064). Expanding from v10 to v11 labels, however, yielded little further gain on the shared v10 evaluation (ΔauROC ≈ 0). Learning curves indicated that this reflects saturation of the random-forest classifier framework (Fig. 3f; Supplementary Fig. 10b,c).

To test transfer across biotypes, we trained random-forest models on QTLs from protein-coding genes, novel lncRNAs, or existing lncRNAs, and evaluated performance on protein-coding targets. At matched training sizes, models trained only on novel or existing lncRNA eQTLs performed comparably to models trained on protein-coding eQTLs (Fig. 3f, Supplementary Fig. 10b). lncRNA eQTLs are therefore informative labels for predicting protein-coding eQTL causality, consistent with shared sequence features among causal regulatory variants across biotypes. Although additional labels did not improve this saturated random-forest framework, they may benefit higher-capacity approaches, such as fine-tuning sequence-to-function models directly, that can make use of larger training sets.

### Heritability enrichment in lncRNA eVariants is highly correlated with regulatory annotations

To evaluate whether common genetic variants regulating novel lncRNA expression and splicing contribute to complex trait heritability, we meta-analyzed stratified LD score regression (S-LDSC) enrichments^31^ for eVariants and sVariants across 87 GWAS traits,^1^ spanning cardiometabolic, hematologic, neuropsychiatric, and anthropometric phenotypes. Excluding e/sVariants mapped in testis improved enrichment, suggesting that pervasive transcription in testis generates variation of limited disease relevance, and so testis-excluded annotations were used throughout the remaining analyses (Supplementary Fig. 11a,b). Resolving enrichment by biotype, heritability was significantly enriched for protein-coding eVariants (3.3-fold, p < 10^-10^) and lncRNA eVariants (all lncRNA: 1.9-fold, p = 3.0*10^-9^; novel lncRNA: 2.0-fold, p = 3.5*10^-4^; existing lncRNA: 1.8-fold, p = 1.4*10^-6^). Enrichment for sVariants was significant only for protein-coding genes (2.9-fold, p < 10^-10^; Fig. 4a).

**Figure 4.**
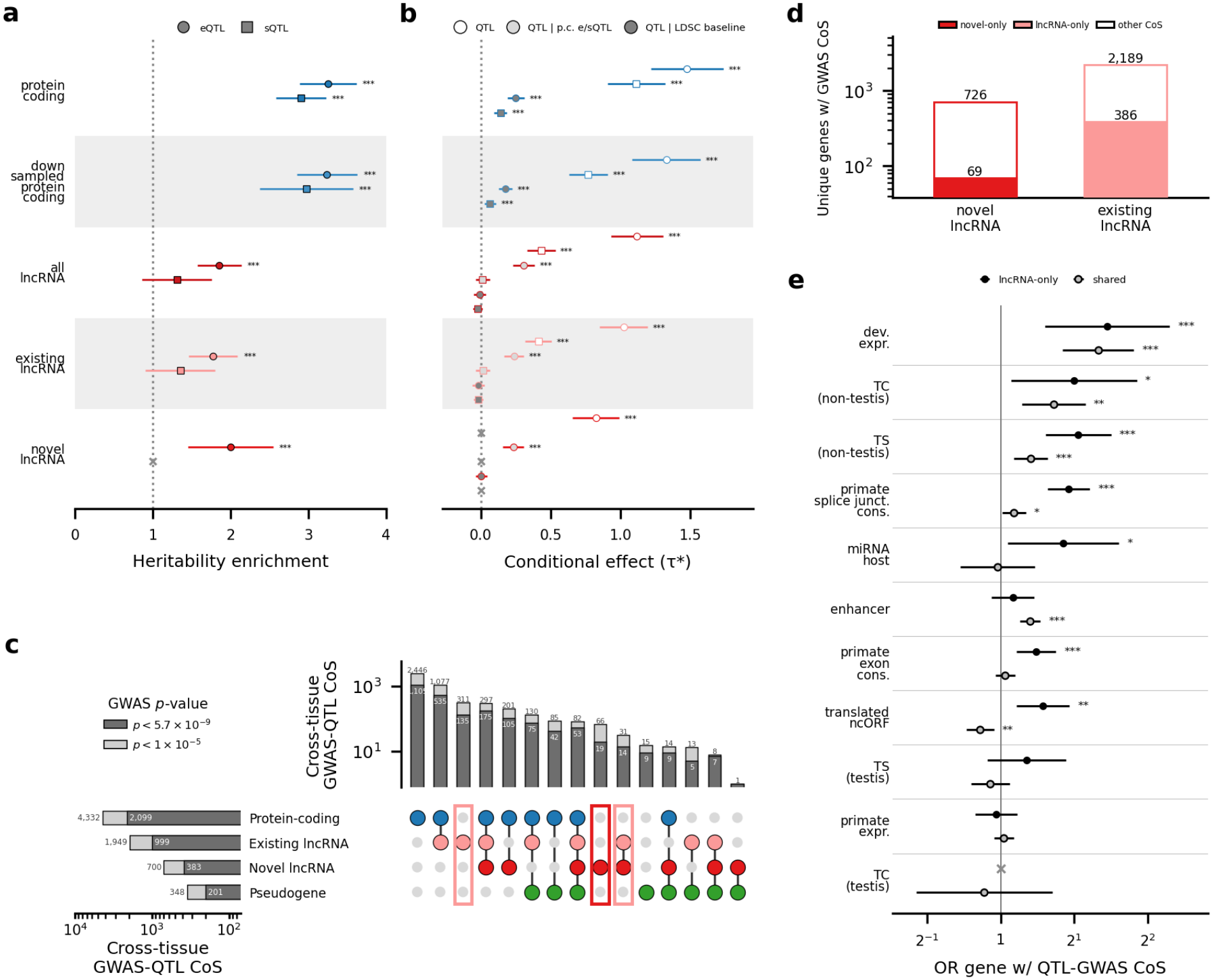
lncRNA QTLs contribute GWAS heritability and colocalize with trait-associated loci. a. Heritability enrichment of cis-eQTL/cis-sQTL annotations for protein-coding genes, protein-coding genes down-sampled to match lncRNA SNP density, all lncRNAs, existing lncRNAs, and novel lncRNAs from S-LDSC (all tissues except testis). Points, inverse-variance-weighted (IVW) meta-analytic mean enrichment across 87 genome-wide association study (GWAS) traits; error bars, 95% confidence intervals (CIs). Dotted line, enrichment = 1. Significance, two-sided test of enrichment ≠ 1 (*, p < 0.05; **, p < 0.01; ***, p < 0.001). Novel lncRNA cis-sQTL annotations are sparse and are excluded (X). lncRNA cis-eQTL but not cis-sQTL annotations are significantly enriched. b. Conditional effect size τ* for the biotype-stratified cis-eQTL/cis-sQTL annotations in a. Open symbols, QTL (marginal); light-filled symbols, QTL | protein-coding e/sQTL (lncRNAs only); filled symbols, QTL | LDSC baseline. Marker shapes and colors as in a. Error bars, 95% CIs. Significance, one-sided test of τ* > 0 (stars as in a). lncRNA cis-eQTL effects remain positive after conditioning on protein-coding QTLs but are attenuated to nonsignificance after the full LDSC baseline. c. UpSet of cross-tissue merged GWAS-QTL CoS loci by colocalizing biotype: protein-coding, existing lncRNA, novel lncRNA, and pseudogene. Light grey bars, loci with GWAS p < 10^-5^; dark grey bars, genome-wide significant subset (GWAS p < 5.7*10^-9^). Colored boxes mark lncRNA-only intersections: novel-only (red); lncRNA-only which is existing-only and/or novel and existing (pink). d. Unique genes with ≥1 GWAS-QTL colocalized set (CoS; GWAS p < 10^-5^) for novel lncRNA and existing lncRNA. Outlined bars, genes in any CoS; solid bars, genes in a CoS whose colocalizing genes are restricted to novel lncRNAs for novel lncRNAs (novel-lncRNA specific) or novel and/or existing lncRNAs for existing lncRNA (lncRNA-specific). e. Logistic odds ratios (ORs) for membership of annotated lncRNAs in a GWAS-QTL CoS (GWAS p < 10^-5^), comparing lncRNA-specific vs shared-with-non-lncRNA CoS. Models include ascertainment covariates: numbers of tissues tested for eQTL and sQTL, and expression as log_10_(TPM + 1) where TPM is the maximum median tissue TPM. Categories are ordered by mean of lncRNA-specific and shared OR. Categories: tissue-concordant expression with non-testis peak organ (TC, non-testis); developmental expression (dGTEx expression at FDR 5% vs intergenic control); tissue-specific expression with non-testis peak organ (TS, non-testis); miRNA host; primate splice-junction conservation (unique constrained bases); tissue-specific expression with testis peak organ (TS, testis); translated non-canonical ORF (ncORF; ribo-seq); primate exon conservation (unique constrained bases); enhancer (transcription start overlap E2G); primate expression (NHP-dGTEx at FDR 5% vs intergenic control); and tissue-concordant expression with testis peak organ (TC, testis). Points, ORs; error bars, 95% CIs; asterisks, two-sided Wald p (* p < 0.05; ** p < 0.01; *** p < 0.001). Grey ×, model not estimable (no TC-testis genes in the lncRNA-only CoS).

To determine whether these enrichments reflect lncRNA-specific contributions or collinearity with the broader regulatory landscape at lncRNA loci, we modeled lncRNA e/sVariants (1) alone, (2) jointly with protein-coding e/sVariants, and (3) jointly with genomic functional annotations marking enhancers, promoters, conserved regions, methylation QTLs, and histone modifications. We quantified each biotype’s conditional effect (τ*) as the standardized per-SNP heritability attributable to each annotation independently of the others in the model.^32^ lncRNA eVariants retained a significant conditional effect alongside protein-coding e/sVariants (τ* = 0.31, p < 10^-10^), whereas lncRNA sVariants did not (τ* = 0.01, p = 0.32). Adding genomic functional annotation tracks fully attenuated the lncRNA eVariant τ*, whereas protein-coding eVariants and sVariants retained a significant conditional effect (τ* = 0.25 and 0.14, respectively; both p ≤ 3.8*10^-10^; Fig. 4b). This was not due to smaller annotation size: protein-coding eVariants downsampled to match lncRNA genomic coverage likewise retained a significant τ* (τ* = 0.18, p < 10^-10^; Fig. 4a,b). Modeling lncRNA eVariants with each baseline track individually showed that active regulatory chromatin annotations (H3K9ac, H3K4me1, TF binding, DNase footprints) accounted for ∼65-78% of the attenuation (Supplementary Fig. 11c). Thus, lncRNA eQTLs (but not sQTLs) carry modest heritability independent of protein-coding QTLs, but are highly correlated with known regulatory context.

### Novel lncRNA QTLs colocalize with proxitropic complex trait associations

To identify individual loci at which lncRNA QTLs are trait-relevant, we jointly colocalized GWAS loci from the same 87 GWAS traits with expression and splicing QTLs of all biotypes across GTEx tissues. Because lncRNA eVariant heritability was largely explained by regulatory chromatin annotations, and several novel lncRNAs were transcribed from enhancers linked to neighboring genes (Supplementary Fig. 12), lncRNA QTLs may often share causal variants with nearby genes.^33^ We therefore asked whether including novel lncRNA QTLs in a multi-trait joint colocalization model would recover additional colocalizations for previously annotated genes.

We identified 726 novel lncRNAs and 2,189 existing lncRNAs with at least one GWAS-QTL colocalization (GWAS p < 10^-5^; Fig. 4c; Supplementary Fig. 13a-d, Supplementary Fig. 14). Both expression and splicing phenotypes of lncRNAs colocalized, though the majority of colocalizations were for expression phenotypes (620 expression only, 59 splicing only, 47 both; Supplementary Fig. 13e). Colocalization rates increased with expression, number of tested introns, and number of tissues tested, but were largely similar across biotypes at matched ascertainment (Supplementary Fig. 13f).

Most colocalizations for lncRNAs (72%), as well as for protein-coding genes (51%), were shared across multiple genes (Supplementary Fig. 15). The subset of colocalizations that were not shared with a nearby gene of another biotype in any tissue constitutes our highest-confidence set of independently trait-relevant lncRNAs. We identified 69 novel lncRNAs with at least one novel lncRNA-specific colocalization (Fig. 4c,d).

Of all lncRNA properties considered, after adjusting for ascertainment confounders such as expression level and the number of tissues tested, developmental expression (OR lncRNA-specific colocalization = 2.5, p = 8.7*10^-4^, OR shared colocalization = 2.2, p = 2.3*10^-7^) and tissue-concordant expression across primates (OR lncRNA-specific colocalization = 2.1, p = 1.1*10^-2^, OR shared colocalization = 1.5, p = 6.0*10^-3^) most increased the odds of lncRNA QTL-GWAS colocalization (Fig. 4e, Supplementary Fig. 16). lncRNA-specific, but not shared, colocalizations were more likely for lncRNAs that contain translated ncORFs, host miRNAs, or have conserved exonic sequence across primates. lncRNAs that overlap enhancers were more likely to have shared, but not lncRNA-specific, colocalizations. lncRNAs with conserved splice junctions were enriched for both lncRNA-specific and shared colocalizations.

Including lncRNA QTLs in a multi-trait model also identified additional colocalizations for neighboring protein-coding genes. Of the 2,330 cross-tissue GWAS-QTL loci that colocalized with both a protein-coding gene and a lncRNA, 956 (41%) were not recovered by a joint model restricted to protein-coding genes (Supplementary Fig. 17a). In whole blood, we compared GWAS colocalization discovery across four model configurations, joint or single-phenotype, each with all biotypes or protein-coding genes only. The joint all-biotype model recovered the most colocalizations, at least 24% more than any restricted model (Supplementary Fig. 17b), and these involved smaller per-gene eQTL effect sizes (Supplementary Fig. 17c,d). However, the joint model did not recover every locus found by the simpler models, so these approaches are complementary rather than nested. The value of including lncRNAs in multi-gene models is illustrated at the OLIG locus on chr21, where colocalization with eosinophil counts in whole blood was detected only when OLIG1, OLIG2, and two neighboring lncRNAs were modeled jointly (Supplementary Fig. 18). OLIG1 and OLIG2 are expressed in eosinophils (Human Protein Atlas v25.1),^34^ but because eosinophils are a minority of whole-blood cells, their eQTL effects are likely diluted in bulk RNA-seq, and so the eosinophil GWAS colocalization was recovered only in the joint model.

Among lncRNA-specific colocalizations, we mapped a novel lncRNA-specific locus in brain frontal cortex (BA9), where sQTLs for usage of a canonical versus cryptic splice acceptor in the novel lncRNA *ENSG00000295459* colocalized with UK Biobank neuroticism score (colocalization confidence set normalized probability of colocalization, CoS_npc_ = 0.98; Fig. 5). *ENSG00000295459* is transcribed antisense to *ARPP21* and overlaps its 5′ end, but *ARPP21* expression did not colocalize with the neuroticism trait. Ribo-seq data support translation of a 168-codon ncORF in the adult brain spanning the canonical junction on ENST00000730226.^4^ Use of the cryptic acceptor would disrupt this ORF (Fig. 5b; Supplementary Fig. 19). Together, these data nominate newly annotated *ENSG00000295459* as a candidate effector at a locus that previous annotations would have missed.

**Figure 5.**
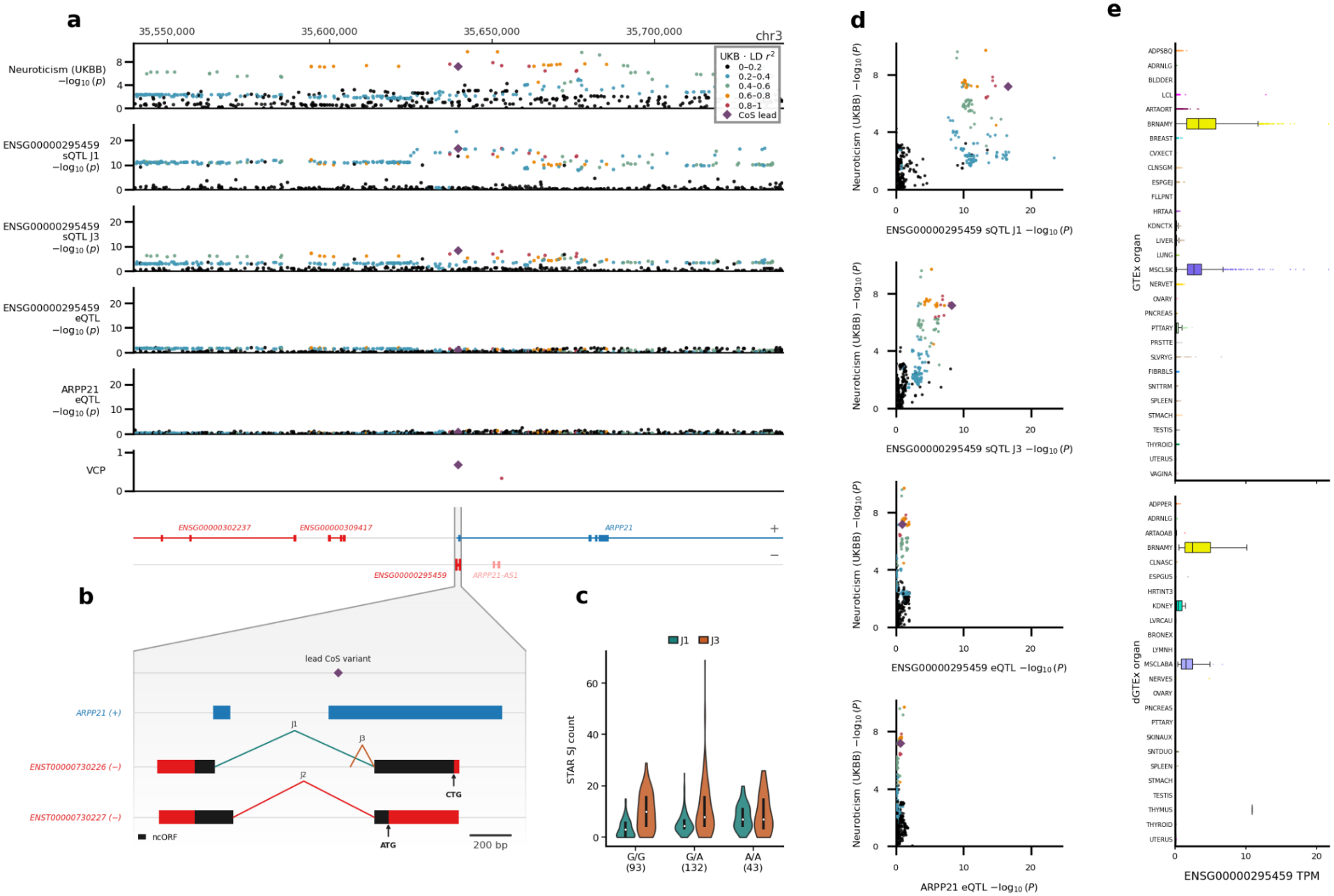
A novel lncRNA frontal cortex sQTL colocalizes with neuroticism GWAS. a. Regional association plots at chr3:35.55-35.70 Mb for neuroticism (UK Biobank) and molecular QTLs in frontal cortex (BA9). Tracks show −log_10_(P) for neuroticism; novel lncRNA ENSG00000295459 sQTLs at junctions J1 (chr3:35638953:35639754:clu_37423_-) and J3 (chr3:35639634:35639754:clu_37423_-); novel lncRNA ENSG00000295459 eQTL; and neighboring protein-coding gene ARPP21 eQTL. Points are colored by LD (r²) with the colocalization (CoS) lead variant (purple diamond; chr3:35639573:G:A). Gene models (bottom) show ARPP21 and ENSG00000295459 genomic context. The neuroticism locus aligns with the lncRNA sQTLs, but not with ARPP21 or lncRNA eQTLs. b. Zoom of the shaded interval in a, showing ARPP21 exons (+ strand), ENSG00000295459 transcript models (− strand), and splice junctions J1, J2, and J3. Black segments mark a Ribo-seq-supported ncORF with arrows indicating ncORF start codons. The CoS lead variant lies 61 bp away from the J3 splice acceptor. c. STAR splice-junction counts for J1 and J3 by genotype at the CoS lead variant (G/G, n=93; G/A, n=132; A/A, n=43). The A allele is associated with higher usage of canonical junction J1 and lower usage of cryptic junction J3, consistent with an sQTL effect shifting splicing toward the annotated acceptor and away from the cryptic acceptor. d. LocusCompare plots of neuroticism −log_10_(P) versus −log_10_(P) for ENSG00000295459 sQTL J1, sQTL J3, and eQTL, and ARPP21 eQTL. Points are colored by LD with the CoS lead as in (a). Neuroticism associations colocalize with the lncRNA sQTLs (CoS_npc_ = 0.98 for both junctions) but not the ARPP21 or lncRNA eQTL. e. Sample-level TPM of ENSG00000295459 across organs in adult GTEx (top) and developmental GTEx (dGTEx, bottom). Box plots show median and IQR; whiskers, 1.5× IQR. ENSG00000295459 is expressed in the brain across development.

## Discussion

The GENCODE v47 release provided the single largest expansion of transcript models between consecutive releases in the project’s history.^4^ Driven by targeted long-read sequencing, this expansion was concentrated in lncRNA gene annotations, which nearly doubled. These new models provided an important opportunity to update established reference transcriptome resources such as GTEx and to better understand the expression, genetic regulation, and trait relevance of lncRNAs. We generated GTEx release v11 by requantifying the GTEx multi-tissue dataset with gene annotation from GENCODE v47 and paired it with recently available developmental and non-human primate transcriptomes from the dGTEx project. Using the updated GTEx resource, we showed that ∼17,000 newly annotated lncRNAs were broadly transcribed, frequently under genetic control, and colocalized with complex traits at hundreds of loci. We further showed that omitting these genes limits complex trait analyses not only for the newly annotated lncRNAs, but also for neighboring, previously annotated genes.

Updated QTL calls for protein-coding genes were highly concordant between v10 and v11, with discordant genes mostly those whose annotation changed or that newly overlapped another gene, which cannot be resolved under GTEx’s unstranded protocol. Novel lncRNAs were mapped as eGenes and sGenes less often than previously annotated lncRNAs, but this difference was largely explained by lower expression and fewer tested introns and tissues, as was observed for lncRNAs in GTEx v8.^25^

lncRNA eQTLs contributed to trait heritability, and 726 newly annotated lncRNAs had a QTL that colocalized with at least one complex trait or disease locus. However, unlike that of protein-coding QTLs, the independent heritability contribution of lncRNA eQTLs was lost after conditioning on functional annotations of active regulatory chromatin. At the level of individual loci, most lncRNA colocalizations were shared with nearby protein-coding genes. At some of these loci, the lncRNA promoter overlapped a predicted enhancer of the neighboring gene, pointing to enhancer-like promoter activity as one source of this sharing.^35^ Many lncRNA-trait associations may therefore indicate trait-relevant regulatory activity rather than a causal role for the lncRNA transcript. Leveraging this shared regulation, modeling lncRNA and protein-coding QTLs jointly recovered weaker effects across neighboring genes that single-phenotype colocalization has limited power to detect. Although several multi-trait colocalization methods have been proposed,^36–38^ only recently have scalable methods been developed to facilitate genome-wide discovery,^39^ and we expect their adoption in other contexts to improve sensitivity to weak, shared effects.^40^

For 69 newly annotated lncRNAs, however, the lncRNA was the only colocalizing gene in every colocalizing tissue, making these the strongest candidates for functional follow-up. Developmental expression and tissue-concordant expression across primates were more predictive of colocalization than sequence conservation, suggesting these as practical filters for prioritizing lncRNAs that lack strong sequence constraint. The strongest predictor, developmental expression, was informative even though colocalization was mapped in adult tissues, indicating that lncRNAs active during development are enriched for trait-relevant regulation in adulthood.^41^ Effects confined to development, however, are missed by adult QTL maps,^42,43^ and developmental QTL resources remain limited to specific tissues and modest sample sizes. As dGTEx and similar resources grow large enough for QTL mapping, they should reveal additional trait-associated lncRNAs whose regulation is specific to development.

lncRNAs with lncRNA-specific colocalizations were enriched for translated non-canonical ORFs. About a quarter of such ORFs yield detectable peptides,^44^ but most encoded microproteins are of unknown function, and distinguishing functional microproteins from incidental translation products remains a central problem for their annotation.^7,44^ Colocalization with complex traits offers one route to prioritization, as at the *ENSG00000295459* locus, where a novel lncRNA sQTL predicted to disrupt a translated ncORF colocalized with a neuroticism GWAS locus. Colocalizations can nominate microproteins for functional follow-up and indicate that some trait associations attributed to lncRNAs may act through the proteins they encode, which could warrant reclassifying these lncRNAs as protein-coding genes as annotation of non-canonical ORFs matures.

Our analysis is limited in several ways. Colocalization nominates regulatory hypotheses but does not distinguish whether effects are mediated by the lncRNA transcript, by regulatory elements at the lncRNA locus, or by another gene regulated by the same variant.^13,35^ Bulk tissue cannot resolve the cell type in which a QTL acts, a particular constraint for lncRNAs, which often function in only a single cell type and can appear lowly expressed in bulk.^16,17^ Because GTEx was sequenced with an unstranded RNA-seq protocol, reads from overlapping genes on opposite strands cannot be assigned unambiguously, which affects the 43% of novel lncRNAs that overlap other genes. GTEx donors, and the GWAS and LD reference panels used here, are predominantly of European ancestry, so QTLs and colocalizations driven by variants rare or absent in European populations will be missed. Finally, GTEx (67% male) and dGTEx (76% male) donors are predominantly male, so lncRNA regulation in female tissues is underrepresented.

As RNA-sequencing profiles additional tissues, developmental stages, and populations, gene annotations will continue to expand. Reference maps of gene expression and its genetic regulation will need to be updated accordingly, providing a continued opportunity to generate novel insights into disease mechanisms. GTEx v11 provides this update for GENCODE v47 and is available through the GTEx Portal and AnVIL for studies built on this annotation, including SMaHT, All of Us, and dGTEx.

## Data Availability

GTEx release v11 data generated in this study are available through the GTEx Portal (https://gtexportal.org). Protected data are available to authorized users through dbGaP (https://www.gtexportal.org/home/protectedDataAccess; accession phs000424.v11.p2).

GTEx v10 results used for comparison were obtained from the GTEx Portal (https://gtexportal.org). Developmental GTEx (dGTEx) and non-human primate dGTEx (NHP-dGTEx) open-access data are available through the GTEx Portal (https://gtexportal.org/home/downloads/developmental-gtex; https://gtexportal.org/home/downloads/nhp-dgtex). Protected dGTEx and NHP-dGTEx data are available through dbGaP (accession: phs003838.v1.p1).

Additional results from this study are available at https://zenodo.org/records/24550349. These include lncRNA classifications, with novel/existing status, genomic context, annotation categories, and expression calls (FDR q-values) against the matched intergenic null for adult GTEx, dGTEx, macaque and marmoset; intergenic-null annotations for each dataset; per-tissue expression calls (FDR q-value); tissue-specificity (τ) values and tissue-concordance calls; eQTL causality cohorts for AlphaGenome analyses (variant–gene–tissue labels with multimodal AlphaGenome scores); S-LDSC QTL annotations; and per-tissue and cross-tissue ColocBoost colocalization results.

Residual GTEx and dGTEx biospecimens have been banked and are available as a resource for further studies (access can be requested on the GTEx Portal at www.gtexportal.org/home/samplesPage). External datasets and software resources used in this study are described in Methods.

## Code Availability

All components of the GTEx alignment, quantification, and *cis*-QTL pipeline are available at https://github.com/broadinstitute/gtex-pipeline. dGTEx analysis and scripts to produce the *in silico* unstranded dGTEx quantifications are available at https://github.com/NHP-dGTEx-dgtex/dgtex-computational-methods. Analysis scripts to produce results related to lncRNA annotation and expression calling, fine-mapped QTL enrichment, AlphaGenome eQTL causality analyses, LDSC heritability enrichment, and GWAS colocalizations, as well as the main and supplementary figures are available at https://github.com/kal26/gtex-lncrnas-paper.

## Acknowledgments

We thank the donors and their families for their generous gifts of biospecimens to the GTEx and dGTEx research projects. We thank William Greenleaf and Linda Kachuri for their valuable input and discussions throughout this project as members of K.A.L.’s PhD committee. The GTEx project was supported by the Common Fund of the Office of the Director of the National Institutes of Health (NIH) (http://commonfund.nih.gov/GTEx). Additional funds were provided by the National Cancer Institute (NCI); the National Human Genome Research Institute (NHGRI); the National Heart, Lung, and Blood Institute (NHLBI); the National Institute on Drug Abuse (NIDA); the National Institute of Mental Health (NIMH); and the National Institute of Neurological Disorders and Stroke (NINDS). This research was supported by NIH grants U24HG012090 to K.A. and S.B.M. K.A.L. is supported by the Stanford Genome Training Program (T32 HG000044).

## Author Contributions

K.A.L.: Conceptualization, Data Curation, Formal Analysis, Investigation, Methodology, Software, Visualization, Writing - Original Draft Preparation, Writing - Review & Editing

D.N.: Conceptualization, Data Curation, Methodology, Resources, Software, Supervision, Writing - Review & Editing

R.J.: Conceptualization, Formal Analysis, Investigation, Writing - Review & Editing E.M.P.: Conceptualization, Methodology, Supervision, Writing - Review & Editing T.P.: Conceptualization, Data Curation, Resources, Writing - Review & Editing F.D.: Conceptualization, Data Curation, Resources, Writing - Review & Editing S.A.: Conceptualization, Writing - Review & Editing

F.A.: Conceptualization, Data Curation, Formal Analysis, Investigation, Methodology, Software, Writing - Review & Editing

J.E.: Conceptualization, Writing - Review & Editing

R.G.: Conceptualization, Funding Acquisition, Resources, Supervision, Writing - Original Draft Preparation, Writing - Review & Editing

K.G.A.: Conceptualization, Funding Acquisition, Project Administration, Resources, Supervision, Visualization, Writing - Original Draft Preparation, Writing - Review & Editing

S.B.M.: Conceptualization, Funding Acquisition, Project Administration, Resources, Supervision, Visualization, Writing - Original Draft Preparation, Writing - Review & Editing

## Methods

### lncRNA gene classification

#### Gene biotype grouping

Gene annotations were obtained from GENCODE (https://www.gencodegenes.org), releases v39 and v47, with historical releases v12, v19 and v26 used for Fig. 1a and Supplementary Fig. 1a. Genes were grouped into protein-coding, long non-coding RNA (lncRNA), small RNA, pseudogene, and artifact classes. The lncRNA class was defined following GENCODE’s documented biotype consolidation: it comprised the generic lncRNA biotype together with the legacy biotypes that GENCODE folded into it (3′-overlapping ncRNA, antisense, bidirectional-promoter lncRNA, lincRNA, macro lncRNA, non-coding, processed transcript, sense-intronic, and sense-overlapping) and TEC. The identical grouping was applied to both annotation versions. Artifact genes were excluded from gene-count summaries.

#### Novel vs. existing lncRNAs

GENCODE v39 and v47 gene, transcript, and exon IDs were matched between releases after stripping version suffixes from identifiers (“stable” IDs). Gene, transcript, and exon intervals were compared as stranded coordinates (chromosome, start, end, strand). Each gene was assigned to one of five version-change categories (Fig. 1b; Supplementary Fig. 1d):

● *Removed gene*: the stable gene ID is present in v39 but absent in v47.
● *No change:* the stable gene ID is present in both v39 and v47, and the gene, its transcripts, its exons, and its exon boundaries are identical between versions.
● *Modified gene:* the stable gene ID is present in both v39 and v47, and at least one transcript or exon was added, removed, or altered in position.
● *Reassigned gene*: the stable gene ID is present in v47 but absent in v39, but at least one gene, transcript, or exon interval with identical stranded coordinates already exists in v39 under a different ID (ID reassignment or restructuring without new sequence content at those intervals).
● *New gene:* the stable gene ID is present in v47 but absent in v39, and no gene, transcript, or exon interval with identical stranded coordinates exists in v39.

A lncRNA gene was labeled “novel” only if it fell in the new-gene category and “existing” otherwise (including reassigned genes).

### Annotation of non-human primate (NHP) orthologs

Macaque and marmoset reference genomes were GCA_003339765.3 (Mmul_10) and GCA_011100555.2 (mCalJa1.2.pat.X), respectively. Species-specific enhanced gene annotations and the human-macaque-marmoset ortholog table were obtained from dGTEx Consortium, 2026.^26^

### Genomic context categories

Each lncRNA gene was classified using strand-aware overlaps. A lncRNA was considered promoter-proximal if any of its transcript transcription start sites (TSSs) fell within 1 kb of any reference transcript TSS on the opposite strand. Mutually exclusive genomic-context categories were assigned with precedence bidirectional > antisense > sense > intergenic (and overlapping > intronic within antisense/sense):

1. *bidirectional*: promoter-proximal to an opposite-strand gene (regardless of body overlap).
2. *antisense, overlapping*: opposite-strand overlap with ≥1 exon (and not bidirectional).
3. *antisense, intronic:* opposite-strand gene-body overlap with no exon overlap (and not bidirectional).
4. *sense, overlapping*: same-strand overlap with ≥1 exon.
5. *sense, intronic:* same-strand gene-body overlap with no exon overlap.
6. *intergenic:* otherwise (no gene-body overlap and not promoter-proximal).

Categories were first assigned relative to protein-coding genes. Genes that remained intergenic after this step were then classified the same way relative to annotated pseudogenes.

Each lncRNA was also classified into the following non-exclusive annotation categories:

● *miRNA host gene*: same-strand gene-body overlap with an annotated miRNA.
● *ncORF*: ≥1 transcript with a non-canonical ORF supported as translated by Ribo-seq, obtained from Perteghella et al.^4^
● *Sequence conserved, exon:* fraction of gene-unique exonic bases exceeding the genome-wide constrained fraction (3.26%) under phastCons scores from the 43-primate Zoonomia Cactus alignment (constrained: phastCons ≥ 0.961; https://cgl.gi.ucsc.edu/data/cactus/zoonomia-2021-track-hub/hg38/).^45,46^ Gene-unique bases exclude positions that overlap any other gene’s exons (either strand).
● *Sequence conserved, splice junction (sj):* same as for exon, but for splice-junction bases, defined as the dinucleotides at each intron boundary (two bases at the donor end and two at the acceptor end).
● *Enhancer-overlapping:* ≥1 transcript TSS (±500 bp) overlaps an ENCODE-rE2G element (promoter, genic, or intergenic class) in any of the 12 GTEx-matched ENCODE-rE2G tissues (Brain Cortex; EBV-transformed lymphocytes; Sigmoid Colon; Transverse Colon; Left Ventricle; Liver; Lung; Skeletal Muscle; Pancreas; Prostate; Not Sun-Exposed Suprapubic Skin; Sun-Exposed Lower Leg Skin). ENCODE-rE2G enhancer–gene predictions were obtained from the ENCODE Portal (https://www.encodeproject.org; thresholded element–gene links, accessions ENCFF194CBN, ENCFF162ADG, ENCFF844AWZ, ENCFF194QZX, ENCFF695YYV, ENCFF216HEG, ENCFF941LWH, ENCFF179LQB, ENCFF808GUC, ENCFF213ARV, ENCFF438NVX, ENCFF557BXA).^47^

### RNA-seq realignment and quantification

GTEx v11 consists of the same RNA-seq samples as GTEx v10 (n=22,970), but uses gene annotation reference GENCODE v47, updated from GENCODE v39. Samples were aligned to human reference genome GRCh38/hg38 (excluding ALT, HLA, and decoy contigs) with STAR v2.7.11b, and quantified with RNA-SeQC v2.4.2 and RSEM v1.3.3. Realignment and requantification followed the standard GTEx production pipeline with all parameters unchanged;^2^ the only input that changed relative to v10 was the gene annotation used in alignment and quantification.

For expression-fraction and per-tissue analyses, samples were restricted to the same RNA-seq analysis freeze as v10 (n = 19,788). Of the 52 primary tissues and two cell lines with at least one sample, those with more than 70 samples (48 primary tissues and both cell lines) were retained for QTL mapping.

### Read-fraction quantification

The percentage of reads assigned to each grouped biotype was computed from STAR per-gene counts. For each gene in each tissue, the gene’s average per-sample fraction was calculated as

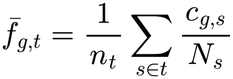

where *c_g,s_* is the count for gene *g* in sample *s*, *N_s_* is that sample’s total counted reads, *n_t_* is the number of samples from tissue *t*, and *f̄_g,t_* is the gene’s average per-sample fraction in that tissue. Genes were grouped by biotype, and the biotype’s average read fraction was the sum of its genes’ average fractions; the biotype median was the median of that average across tissues. STAR’s ambiguous-read category “N_ambiguous” (reads overlapping features on both strands, which are unassignable under unstranded protocols) was carried independently through this aggregation.

### Annotation-level strand ambiguity

As in the previous GTEx release, RNA-SeQC quantifies genes with a custom collapsed gene-annotation model that removes any exonic base pairs overlapping another gene on either strand and counts only the remaining bases. For each gene, the gene-level ambiguous fraction (% ambiguous) was defined as

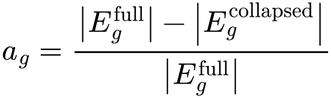

where *a_g_* is the ambiguous fraction of gene *g*, |*E_g_*^full^| is the number of base pairs in the union of the gene’s exons in the full annotation, and |*E_g_*^collapsed^| is the number of those exonic base pairs that survive in the collapsed annotation.

### dGTEx stranded-versus-unstranded concordance

To test whether additional, overlapping genes in the v47 annotation degraded quantification under an unstranded protocol, we used dGTEx, which was sequenced stranded and can therefore be quantified with strand information retained or discarded. All dGTEx RNA-seq BAMs were quantified with RNA-SeQC against stranded and unstranded collapsed models built from GENCODE v39 and, separately, from GENCODE v47, matching the unstranded collapsed-model quantification used for adult GTEx. Within each annotation version, each gene’s stranded TPM was compared to its unstranded TPM from the matched collapsed model, treating stranded TPM as ground truth. Analyses were restricted to protein-coding, lncRNA, and pseudogene genes present in both TPM matrices for that comparison (and, for cross-version panels, in both annotation versions). Agreement was summarized with Lin’s concordance correlation coefficient (CCC, custom NumPy v2.5.4 implementation),^48^ computed (i) pooled over sample and gene pairs within each annotation version (Supplementary Fig. 2c,d) and (ii) per gene across samples. Genes that newly became highly ambiguous were defined as >75% ambiguous in v47 and ≤75% ambiguous in v39.

### GTEx v10-v11 expression concordance

For genes present in both GENCODE v39 and v47, we compared portal median TPMs between GTEx v10 and v11 across the 54 shared bulk tissues. Agreement was summarized with Lin’s CCC on log_10_(TPM+1). A gene–tissue pair was called strongly discordant if |log10((TPMv11 + 0.1)/(TPMv10 + 0.1))| ≥ 1 (≥10-fold after a 0.1 TPM pseudocount). Genes were classified by their biotypes in GENCODE v47.

### Expression detection against a matched intergenic null

Rather than applying a fixed TPM threshold, each gene was tested for expression above a length-matched, local, intergenic background (intergenic null).^25,49^

### Null construction

Exons were taken from the collapsed gene model used for quantification (unstranded-collapsed GENCODE v47 for adult GTEx; stranded-collapsed GENCODE v47 for dGTEx; stranded-collapsed species-specific enhanced annotations for macaque and marmoset). A genome-wide intergenic background was defined from the corresponding full annotation by subtracting all gene intervals extended by ±1,000 bp from the genome. Alt, random, unplaced, and mitochondrial contigs were excluded. For each collapsed exon, one length-matched null interval was placed in intergenic sequence by searching outward from the exon start, testing the next downstream candidate then the next upstream candidate at each step and taking the first interval long enough to fit (so equidistant ties prefer downstream). Placed intervals were removed from the available background so that null exons never overlapped one another. Null coordinates replaced the real exon coordinates in the collapsed GTF, and the resulting matched-null annotation was quantified with RNA-SeQC v2.4.2 identically to the real genes.

### Statistical test

For each gene, the gene’s read counts across samples were compared to the read counts of its matched null across samples using a one-sided paired Wilcoxon signed-rank test (scipy.stats.wilcoxon; alternative: gene > null; asymptotic approximation). Only genes with at least one read count were tested. A gene was called "expressed" at Benjamini-Hochberg FDR < 0.05 across tested genes.

### Application across cohorts

The test was applied cohort-wide (samples pooled) and for each tissue with n ≥ 10 samples in four datasets: adult GTEx v11 (n = 19,788), developmental GTEx (dGTEx; n = 332), and lncRNA orthologs in macaque (n = 372) and marmoset (n = 314; Fig. 1d, Supplementary Fig. 4). The following annotations were added to each lncRNA, based on its expression in GTEx, dGTEx, and in macaque and marmoset NHP-dGTEx:

● *GTEx expressed: e*xpressed at FDR 5% vs intergenic null either cohort-wide across GTEx or in at least one GTEx tissue.
● *Developmentally expressed*: expressed at FDR 5% vs intergenic null either cohort-wide across dGTEx or in at least one dGTEx tissue.
● *Macaque expressed:* macaque ortholog expressed at FDR 5% vs intergenic null either cohort-wide or in at least one macaque tissue.
● *Marmoset expressed:* marmoset ortholog expressed at FDR 5% vs intergenic null either cohort-wide or in at least one marmoset tissue.
● *Primate expressed*: Macaque expressed or Marmoset expressed.

### Tissue specificity

Tissue specificity was quantified with Tau (τ), which ranges from 0 (ubiquitously expressed) to 1 (tissue-specific).^50^ For every gene expressed in GTEx, τ was computed from per-tissue median TPM across *T* = 52 primary adult GTEx tissues (excluding the two cell lines, EBV-transformed lymphocytes and cultured fibroblasts). With *x_t_* = log*_10_*(median TPM*_t_* + 1) and *x_max_* = max*_t_ x_t_*:

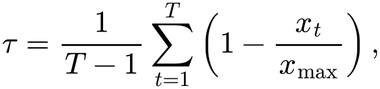

undefined when *x_max_* = 0. Genes were classified as housekeeping (0 ≤ τ ≤ 0.15), midrange (0.15 < τ ≤ 0.85), or tissue-specific (τ > 0.85).

Each tissue-specific gene was initially categorized to the tissue with the maximum median TPM across samples in the tissue (highest-expression tissue). Because pervasive transcription in testis can dominate this assignment, we also recomputed τ excluding testis samples. Tissue-specific genes whose highest-expression tissue across all tissues was testis, but that remained tissue-specific when τ was computed without testis, were reassigned to their highest-expression non-testis tissue (Supplementary Fig. 5d). Genes that were tissue-specific only when testis was included remained categorized as testis-specific. Highest-expression tissues were summarized at the organ level using GTEx tissue-organ mappings for reporting and cross-species comparison.

To test whether tissue specificity differed by biotype after accounting for expression level, we modeled tissue-specific status (τ > 0.85) with logistic regression (statsmodels v0.14.6 logit), with gene biotype (novel lncRNA as the reference) and expression (maximum log_10_(TPM +1) across tissues) as predictors. Separately, within novel and within existing lncRNAs, we modeled tissue-specific status as a function of genomic context (intergenic as the reference), again adjusting for expression (maximum log10(TPM +1) across tissues).

### NHP-concordant tissue expression

To assess whether tissue-specific expression patterns were shared with non-human primates, we considered GTEx tissue-specific lncRNAs (τ > 0.85) that had a macaque and/or marmoset ortholog called expressed in NHP-dGTEx. For each ortholog, we identified the tissue site of maximum median TPM and asked whether this site corresponded to the human highest-expression organ by exact organ name or Uberon ID match. When the top-ranked NHP site was testis, the second-ranked site was also considered for a match. lncRNAs meeting these criteria were defined as having tissue-concordant expression.

### Mapping cis-QTLs

cis-eQTLs and cis-sQTLs were mapped in each of the 50 GTEx tissues with n > 70 samples as part of GTEx release v11. The QTL mapping reused the established GTEx inclusion criteria and pipeline unchanged from v8-v10;^2^ the only modified input was the GENCODE v47-based quantification.

### Expression phenotypes

Gene-level read counts and TPM were filtered to genes with > 0.1 TPM in ≥ 20% of samples and ≥ 6 unnormalized reads in ≥ 20% of samples. Retained genes were normalized between samples by the trimmed mean of M-values (TMM) method and then inverse-normal-transformed across samples for each gene.

### Splicing phenotypes

Splicing was quantified as LeafCutter intron-excision ratios. Splice junctions were extracted from each realigned, duplicate-marked BAM with regtools v1.0.0 (junctions extract -a 8 -m 50 -M 500000 -s XS) after restricting to uniquely mapped reads (mapping quality 255) that passed STAR’s built-in WASP allelic-mapping-bias filtering (--waspOutputMode SAMtag) (excluding reads tagged vW:i:2-vW:i:7). Junctions were clustered into intron-excision events with LeafCutter as implemented in the GTEx pipeline (cluster_prepare_fastqtl.py), retaining clusters with at least 30 supporting reads and an intron-usage ratio of at least 0.001, and capping intron length at 500 kb (--min_clu_reads 30 --min_clu_ratio 0.001 --max_intron_len 500000); introns with low counts or low complexity were removed, and per-cluster excision ratios were normalized and inverse-normal-transformed for QTL mapping.

### Covariates

Each tissue’s model included the same 5 genotype principal components, sex, and known technical covariates (sequencing platform, PCR protocol) as in GTEx v10, with updated PEER factors (R peer v1.3, run with the GTEx pipeline run_PEER.R) to capture latent technical and biological variation. The number of PEER factors for eQTLs was set by tissue sample size: 15 for N < 150, 30 for 150 ≤ N < 250, 45 for 250 ≤ N < 350, and 60 for N ≥ 350. The number of PEER factors for sQTLs was set as 15 regardless of sample size.

### Association testing and significance

cis-QTLs were mapped with tensorQTL v1.0.10 on variants with minor allele frequency (MAF) ≥ 0.01 across all samples in the GTEx v9 whole-genome sequencing SHAPEIT2-phased VCF (953 donors). The same set of variants was used across all tissues. The cis window was ±1 Mb around the gene transcription start site for eQTLs and sQTLs. For each gene (eQTL) or intron (sQTL), an empirical phenotype-level p-value was obtained from a beta-distribution approximation to a permutation null. Benjamini-Hochberg FDR was applied across eQTL or sQTL phenotypes, and a gene was called a significant eGene if q < 0.05 for its expression phenotype and a significant sGene if q < 0.05 for at least one intron phenotype.

### GTEx v10-v11 QTL concordance

For genes tested in both releases, we compared gene-level significance using the minimum q across the 50 QTL tissues in each release (genes untested in a release were assigned q = 1). Among genes called at FDR 5% in one release, we estimated Storey’s π_1_ (λ = 0.5) from their beta-approximated p-values in the other release. A gene was strongly discordant if q < 0.01 in one release and q ≥ 0.05 in the other (Supplementary Fig. 6).

### Predictors of eGene and sGene status

Among annotated lncRNAs, we modeled any-tissue eGene or sGene status (FDR 5% in ≥1 tissue) with logistic regression (statsmodels logit). We modeled e/sGene status on the annotation alone and on the annotation and ascertainment covariates: log10(maximum median tissue TPM + 1) and the number of tissues in which the gene was tested for eQTL or sQTL. sGene models additionally included log_10_(maximum number of tested introns + 1). Odds ratios were obtained from the annotation coefficient with Wald 95% CIs; fits with fewer than three positives or three negatives, or without annotation contrast among positives, were treated as not estimable.

### Statistical fine-mapping

Expression and splicing phenotypes with a significant cis-QTL (q < 0.05) were fine-mapped per tissue with the Sum of Single Effects model SuSiE, run via tensorQTL v1.0.10.^51^ For each phenotype, individual-level SuSiE was fit within the cis window using the same genotypes, normalized phenotypes, and covariates as the association scan. SuSiE was run allowing up to L = 10 causal signals per phenotype, with 95% credible sets and a minimum within-set purity (minimum absolute pairwise correlation) of 0.5. Credible sets failing the purity threshold were discarded. The credible-set lead variant was the variant of maximum posterior inclusion probability (PIP). Single-variant credible sets were defined as credible sets containing exactly one variant.

### Functional enrichment of fine-mapped QTL variants

#### VEP Annotations

Variants were annotated with Ensembl VEP v113.3 (cache 113_GRCh38),^52^ run with the regulatory build enabled and against GENCODE v47. Each variant received two kinds of labels. First, regulatory labels indicating overlap with an Ensembl regulatory element (e.g., enhancer, promoter, promoter-flanking region, open chromatin, CTCF binding site, or TF binding site) independent of any gene. Second, transcript-consequence labels (e.g., non-coding-transcript exon, splice site [acceptor, donor, and splice-region consequences merged into one category], and intron), each recorded separately according to whether the affected gene was a lncRNA or a protein-coding gene. Because a variant can overlap more than one gene, a single variant could carry both a lncRNA and a protein-coding version of a consequence label.

#### Variant selection

For each variant we recorded its maximum SuSiE PIP across all credible sets belonging to genes of a given biotype and QTL type. We considered two approaches for defining likely-causal variants (Supplementary Fig. 9e): (i) lead variant: the highest-PIP variant in each credible set, regardless of PIP; and (ii) PIP threshold: variants with maximum PIP above a chosen threshold.

#### Enrichment estimate

Enrichment of each functional annotation among likely-causal variants was then estimated by Firth bias-corrected logistic regression (firthmodels v0.7.2). The outcome was whether a variant was likely causal (maximum PIP above the threshold, or lead variant); the predictor was a binary indicator of whether the variant overlapped the annotation; and allele frequency was included as a covariate. The test universe was all variants at MAF > 0.01 within ±1 Mb of any TSS of a gene of that biotype that had at least one credible set. Fold enrichment was the exponentiated annotation coefficient, exp(*β*) , with 95% CI exp(*β* ± 1.96 · SE) and a Wald p-value on that coefficient.

### AlphaGenome variant-effect classifier

We evaluated the expanded GTEx eQTL catalogs as supervised labels for eQTL causality prediction, following AlphaGenome’s supervised “Causality (RF)” approach,^29^ with one deviation in the negative set noted below. Variants were scored in 1,048,576 bp sequence windows with the AlphaGenome all_folds model (Kaggle release google/alphagenome/jax/all_folds, version 1) using alphagenome 0.6.1, alphagenome-research 0.2.0 and alphagenome-ft 0.1.9. Each catalog was processed against its matched gene annotation by overriding AlphaGenome’s default GENCODE v46 annotation tables with custom GTF and splice-site feather files built from GENCODE v39 (GTEx v10) or GENCODE v47 (GTEx v11). The full GTF for each version was parsed with pyranges 0.1.4 and written to feather format, and splice-site start and end feathers were derived from all annotated transcript introns with AlphaGenome’s process_gtf.py.

### eQTL dataset

Positive examples were fine-mapped variant-gene-tissue pairs with SuSiE PIP ≥ 0.9. Across lncRNA and protein-coding genes, this positive label set comprised 84,680 variant-gene-tissue pairs in v10 (60,663 protein-coding; 24,017 lncRNA) and 96,728 in v11 (60,478 protein-coding; 36,250 lncRNA, of which 6,717 novel), a 14% increase driven almost entirely by additional lncRNA eQTLs (Supplementary Fig. 10a). Candidate negatives were all cis-tested variants (from the GTEx cis-QTL nominal “allpairs” associations) that were not members of any SuSiE 95% credible set. As the publicly available GTEx v10 data report per-variant PIPs only for credible-set members, credible-set exclusion served as our low-PIP proxy in place of AlphaGenome’s PIP ≤ 0.01 threshold. Both positives and negatives were restricted to single-nucleotide variants.

Distance matching followed AlphaGenome’s scheme: for each gene we defined a single TSS as the median genomic coordinate of its transcript TSSs, took log (1+ |variant position – TSS|), binned that distance into 10 equal-width bins, and within each bin retained equal numbers of positives and negatives (the minimum of the two class counts), yielding exact 50/50 class balance in both training and evaluation cohorts; bins with no available negatives were dropped.

### Zero-shot prediction

Zero-shot performance used AlphaGenome’s gene-specific RNA-seq scorer (gene-mask log-fold-change over the target gene) in the eQTL’s matched tissue, evaluated as the absolute effect on the same distance-balanced cohort. Variants with no matched-track score were assigned an effect of 0 so that the baseline was evaluated over the full cohort.

### Supervised prediction

Features were AlphaGenome multimodal variant scores computed with the authors’ recommended scoring configurations (the full recommended scorer set returned by get_recommended_scorers(), spanning RNA-seq, CAGE, PROCAP, ATAC, DNase, histone and TF ChIP, splice-site usage, splice sites, splice junctions, polyadenylation, and contact maps). Gene-mask scorers were evaluated at each eQTL’s target gene and center-mask scorers were centered on the variant, and we used the absolute value of each score as a feature. AlphaGenome’s splice-junction scorer defaults to protein-coding gene masks; we disabled that filter so junction scores were also assigned to lncRNA (and other non-coding) genes, yielding the same 19 features for pooled and lncRNA-only models. Remaining missing scores were median-imputed, with the imputer fit within each training fold. The classifier was RandomForestClassifier (scikit-learn v1.9.0, 100 trees, max_depth 5, otherwise default).

### Cross-validation

We used 5-fold chromosome cross-validation over all autosomes and chrX, interleaved by chromosome index so that large and small chromosomes were mixed across folds. In each fold, one model was trained on the non-test chromosomes and used to score the held-out chromosomes. The v10 and v11 catalogs were trained separately with the same fixed fold partition.

### Catalog comparison

To compare catalogs, we applied the v10-trained and v11-trained fold models, together with the matched-track zero-shot score, to the same held-out test cohorts so that all three scores were available for every example. Performance was a sample-size-weighted mean of per-tissue auROCs (tissue-weighted auROC) within each fold; we report the mean ± fold-level 95% CI across folds and compare conditions with two-sided paired t-tests across folds. Because the shared v10 evaluation cohort is defined by v10 fine-mapping and the v10 gene annotation, the catalog comparison on v10 holdouts is conservative for the v11-trained model.

### Learning curves

The same tissue-weighted, fold-level summary was used for learning-curve and matched-N transfer analyses on the v11 catalog only. Training cohorts were subsampled to matched sizes across train biotypes; evaluation used the full rebalanced v11 chromosome-fold holdouts.

### GWAS heritability partitioning by stratified LD score regression

Heritability enrichment of QTL annotations was estimated with stratified LD score regression (S-LDSC; ldsc v1.0.1) ^31,32,53^ across 87 traits spanning cardiometabolic, hematologic, neuropsychiatric, and anthropometric phenotypes from the Barbeira et al. GTEx-imputed GWAS catalog (https://doi.org/10.5281/zenodo.3629742; trait abbreviations are listed in Barbeira et al. Supplementary Table 2).^1^ All analyses used 1000 Genomes Phase 3 European-ancestry genotypes on GRCh38 as the LD reference, restricted regression to HapMap3 SNPs excluding the MHC, used precomputed HapMap3 (no-MHC) LD-score regression weights, and supplied European allele frequencies from the same 1000 Genomes panel; custom annotation LD scores and regressions were computed on autosomes 1-22. S-LDSC reference files (baseline-LD v2.2, 1000 Genomes Phase 3 European-ancestry genotypes on GRCh38, HapMap3 SNP lists and LD-score regression weights) were obtained from https://zenodo.org/records/10515792.

### Continuous QTL annotations

Following the MaxCPP approach,^54^ we built continuous annotations from SuSiE fine-mapping. For each SNP, the annotation value was its maximum SuSiE PIP over all credible sets of the genes and tissues contributing to that annotation. Annotations were built separately for eQTLs and sQTLs and either over all genes, combined lncRNAs (existing + novel), protein-coding, existing lncRNA, or novel lncRNA. Following Tashman et al.,^55^ we required annotations to overlap at least 1.7% of 0.01 cM blocks for well-calibrated S-LDSC inference. All biotype and QTL combinations used in primary analyses met this threshold except novel lncRNA sQTL (testis-excluded annotation: 0.49% of 0.01 cM blocks), which was therefore omitted from further analysis (Supplementary Fig. 11a). For each biotype and QTL type, we constructed a version pooling all 50 QTL tissues and a version pooling all tissues excluding testis. Excluding testis QTLs improved enrichment for lncRNA and protein-coding QTLs, suggesting that pervasive transcriptional activity in testis generates QTL variation of limited disease relevance, despite testis contributing the largest number of lncRNA eQTL and sQTL credible sets (Fig. 3b,d; Supplementary Fig. 11b). Testis-excluded annotations were therefore used for primary analysis.

### Heritability enrichment

To estimate enrichment, S-LDSC was run with each continuous QTL annotation added individually to a custom baseline: baseline-LD v2.2 with the GTEx eQTL MaxCPP track removed but all remaining annotations retained (QTL | baseline). For each annotation and trait, we obtained the LDSC enrichment statistic and its standard error, with enrichment defined as

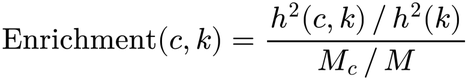

where *h*^2^(*c*,*k*) is the heritability of trait *k* captured by annotation *c*, *h*^2^(*k*) is the trait’s total SNP heritability, and *M_c_* / *M* is the proportion of reference SNPs in the annotation (for continuous annotations, *M_c_* is the sum of annotation values). Coefficients were estimated under the overlapping-annotation model. Per-trait enrichments were combined across the 87 traits by inverse-variance-weighted (IVW) meta-analysis (custom NumPy v2.5.4 implementation),

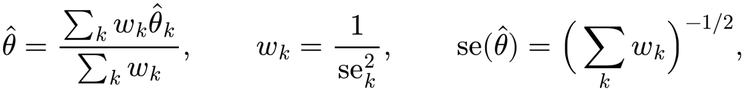

where *θ̂_k_* and se*_k_* are the estimate and standard error for trait *k*, *θ̂* is the meta-analyzed estimate, and *K* is the number of traits. When more than one trait contributed, the standard error of the meta-estimate was scaled by a multiplicative dispersion factor √(Q/(K−1)), equivalent to the weighted-regression aggregation in GTEx Consortium, 2020 (Supplementary Section 13.2).^2^

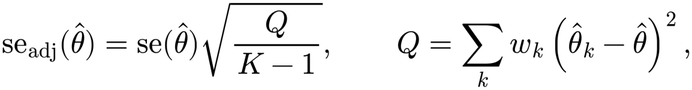

where Q is Cochran’s heterogeneity statistic. This factor may be less than 1 when traits are under-dispersed relative to their standard errors. Enrichment was tested two-sided against the null value of 1. Primary enrichment analyses used testis-excluded single-annotation models for protein-coding, existing lncRNA, and novel lncRNA eQTL and sQTL tracks.

### Independent attribution of heritability

To quantify how much heritability each QTL annotation explains independently of other annotations in the model, we used the standardized effect size τ* of Gazal et al.^32^

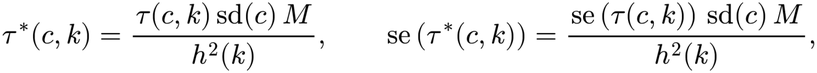

where τ(c,k) is the S-LDSC regression coefficient for annotation c in trait k, se(τ(c,k)) is its block-jackknife standard error from S-LDSC, sd(c) is the standard deviation of the annotation across reference SNPs with MAF ≥ 0.05, h^2^(k) is the estimated SNP heritability of trait k, and M is the number of reference SNPs with MAF ≥ 0.05 (M = 5,956,110). Thus τ* is the proportionate change in per-SNP heritability associated with a one standard-deviation increase in the annotation, conditional on all other annotations in the model. Per-trait τ* estimates were meta-analyzed across the 87 traits by the same IVW procedure and tested one-sided against the null of 0.

For each biotype and QTL type we estimated τ* under three conditioning regimes: (i) QTL alone, in which the focal annotation was added only to the "base" (all-SNPs) track of baseline-LD v2.2; (ii) QTL | p.c. e/sQTL for lncRNA annotations, in which the focal annotation was added to the "base" (all-SNPs) track of baseline-LD v2.2 together with protein-coding eQTL and sQTL annotations; and (iii) QTL | LDSC baseline, in which the focal annotation was added to the full baseline-LD v2.2 model excluding the GTEx eQTL MaxCPP track.

To identify which baseline features drive attenuation of lncRNA QTL τ*, we additionally fit one-track models in which the focal QTL annotation was conditioned on the base track plus a single baseline-LD v2.2 annotation (or GTEx protein-coding e/sQTL) at a time. For each track we meta-analyzed τ* across traits and quantified attenuation as

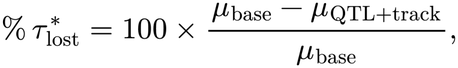

where μ_base_ is the meta-analyzed τ* of the focal QTL annotation conditioned on the base track only (QTL alone) and μ_QTL+track_ is its meta-analyzed τ* when conditioned on the base track plus the single added track. Attenuation was computed only when μbase > 0.

### Downsampled protein-coding annotation

Because protein-coding QTL annotations cover substantially more of the genome than lncRNA annotations, we constructed a size-matched protein-coding control: protein-coding genes with QTL credible sets were randomly ordered and included one gene at a time (retaining all credible sets for each selected gene) until the percent of 0.01 cM blocks overlapped best matched that of the combined lncRNA (existing + novel) testis-excluded annotation. Enrichment and conditional effect size (τ*) for this downsampled protein-coding annotation were then estimated under QTL alone and QTL | LDSC baseline and compared to full protein-coding and lncRNA annotations (Fig. 4a,b).

### Colocalization with GWAS for complex traits and disease

#### Input phenotypes

Colocalization was performed with ColocBoost v1.0.4 ^39^ via pecotmr v0.5.0, run separately within each GTEx tissue using GTEx v11 expression and splicing phenotypes. Analysis was organized by genome-wide LD blocks defined from a European-ancestry recombination map,^56^ with the classical MHC interval on chromosome 6 (25-34 Mb) excluded. Within each tissue, ColocBoost was run once per LD block on all variants with MAF > 0.01 within the LD block, using individual-level data for expression and splicing QTLs for all genes within a ±1 Mb window around the LD-block, and GWAS associations from summary statistics for the same 87-trait catalog described previously.^1^

Modeling all molecular QTL and GWAS traits in the locus jointly allows shared signals to boost discovery power and distinguishes colocalizations involving only lncRNA phenotypes from those shared with neighboring genes. To keep each run computationally tractable and focused on potentially informative phenotypes, two inclusion filters were applied:

● QTL phenotypes: an expression or splicing phenotype was included only if it had at least one fine-mapped variant with SuSiE PIP > 0.05 (not necessarily in a SuSiE credible set).
● GWAS traits: a trait was included only if at least one variant within the LD-block variant window had nominal association significance p < 10^-5^.

GWAS associations were input with a European-ancestry LD reference computed from the GTEx v9 phased WGS VCF, restricted to 833 donors reported as European. If no GWAS trait passed the p-value filter, a QTL-only ColocBoost model was still run for that block.

When the number of genes with SuSiE PIP > 0.05 whose gene body overlapped the ±1 Mb padded window exceeded 80 for that tissue (349 out of 68,250 tissue × LD blocks, 55 unique LD blocks), the LD-block variant window was bisected and each piece was analyzed separately, still with ±1 Mb gene padding about each piece. Blocks that remained unfinished after 24 hours with 32 CPUs were further subdivided by repeated midpoint cuts until they converged (299 out of 68,250 tissue × LD blocks, 72 unique LD blocks).

### Multi-trait joint colocalization

A single ColocBoost model was fit for each GTEx tissue-LD block combination. Colocalization Confidence Sets (CoS) and Uncolocalized Confidence Sets (uCoS) were assembled from that fit under two nested stringency profiles (weight fudge factor=1.5; coverage=0.95, min_abs_corr = 0.5 for both):

● Relaxed: CoS NPC ≥ 0.2, per-outcome NPC ≥ 0.2, CoS p-value ≤ 0.001; uCoS NPC ≥ 0.2 and p ≤ 0.001
● Robust: CoS NPC ≥ 0.75, per-outcome NPC ≥ 0.2, CoS p-value ≤ 0.001; uCoS NPC ≥ 0.2 and p ≤ 10^-5^

### Trimming phenotypes from sets

Each CoS or uCoS containing a GWAS trait was classified as genome-wide significant if the CoS or uCoS variant(s) had nominal GWAS p-value < 5.7*10^-9^,^1^ or subthreshold if the CoS or uCoS variant(s) had nominal GWAS p-value < 10^-5^. QTL phenotypes in each CoS and uCoS were classified as outside the *cis* window if all CoS or uCoS variant(s) fell further away than 1 Mb from the QTL gene’s TSS (Supplementary Fig. 13a,b). QTL phenotypes that were outside the *cis* window, and GWAS phenotypes that did not meet the subthreshold p-value cutoff were removed from the set.

### Classification of biotype-specific CoS

Within each LD-block region, each robust set was paired with one relaxed set by the overlap of their variant lists (Jaccard index = size of the intersection divided by size of the union). A match was accepted in the following order:

1. The variant lists were identical.
2. One list contained the other and the Jaccard index was at least 0.5.
3. The Jaccard index was at least 0.5 and the two sets shared a gene or trait.
4. The Jaccard index was at least 0.8.

Containment was allowed in either direction because differing parameters in the robust assembly can recluster variants and add genes or traits, so the robust set is not always a subset of the relaxed set. A robust set with no relaxed set meeting these criteria was treated as either specific or shared based solely on the contents of the robust set. Using lncRNAs and then protein-coding genes as the focal biotype, each CoS containing at least one gene of the focal biotype was classified as follows:

● Biotype-specific (robust): only genes in the focal biotype appear in both the robust and relaxed sets.
● Biotype-specific (weak): the robust set contains only genes in the focal biotype, but the relaxed set additionally includes neighboring non-focal-biotype genes.
● Shared: the robust set includes one or more non-focal-biotype genes.

Biotype-specific (weak) loci were grouped with Shared in further analysis.

### Enhancer-linked lncRNA-protein-coding pairs

We considered focal-gene and protein-coding gene pairs with TSSs within 1 Mb. A focal gene TSS was called linked to a protein-coding gene if it overlapped (±500 bp) an ENCODE-rE2G enhancer whose predicted target was that protein-coding gene. Shared QTL status was defined as membership of the focal gene in a CoS that also contained the paired protein-coding gene. Within genomic-distance bins (<1 kb, 1–10 kb, 10–100 kb, 100 kb–1 Mb), we fit univariate logistic regression of shared-colocalization status on linked-enhancer status, separately for novel lncRNA, existing lncRNA, and protein-coding focal-gene pairs.

### Cross-tissue aggregation

A fully joint multi-tissue, multi-trait model was not computationally feasible. Instead, robust GWAS-QTL CoS from all tissues were collapsed into shared loci. Only robust GWAS-QTL CoS that contained at least one QTL gene were included. QTL-only or GWAS-only uCoS and CoS were excluded. Absolute LD correlation |r| was evaluated over cross-CoS variant pairs using the GTEx European-ancestry LD reference. CoS were merged if any of the following held:

● The two CoS had the same lead variant.
● The two CoS shared at least one CoS variant and the minimum cross-CoS |r| was > 0.5.
● The two CoS shared at least one CoS variant and the median cross-CoS |r| was > 0.8.

This linkage was applied transitively across tissues, GWAS traits, and LD-block regions, so that a single locus pooled every qualifying CoS mapping to the same locus.

Each cross-tissue locus was labeled from the union of QTL gene biotypes across its member CoS, using the same lncRNA-specific (robust), lncRNA-specific (weak), and Shared definitions above. A locus was classified cross-tissue lncRNA-specific when that union was robustly lncRNA-specific in all colocalizing tissues.

### Predictors of GWAS–QTL colocalization

Among annotated lncRNAs, we modeled membership in a cross-tissue GWAS-QTL CoS (GWAS p < 10^-5^) with logistic regression. Outcomes were analyzed as two models: (i) lncRNA-specific CoS (robust) and (ii) shared CoS (including lncRNA-specific weak remapped to shared). Models included log_10_(maximum median tissue TPM + 1) and the numbers of tissues tested for eQTL and sQTL as covariates.

### VEP enrichment of CoS lead variants

We tested VEP annotation enrichment among unique genome-wide-significant CoS lead variants, stratified by CoS composition (lncRNA-only, protein-coding-only, or mixed). The background was the full set of non-colocalized variants in the cis windows of the corresponding biotype(s); for mixed CoS, the background was the intersection of lncRNA and protein-coding cis windows. Enrichment was estimated by logistic regression of case status on each annotation with allele frequency as a covariate.

### Recovery of GWAS-QTL colocalizations with phenotype subsets

To test whether joint multi-trait modeling, novel lncRNA phenotypes, or non-protein-coding QTLs were required to recover GWAS-QTL colocalizations, we started from robust joint GWAS-QTL CoS (GWAS p < 5.7*10^-9^) and re-fit each with fewer phenotypes:

● *Protein-coding only*: protein-coding QTL phenotypes only; limited to original CoS that contained both protein-coding and non-protein-coding QTL phenotypes.
● *Excluding novel lncRNAs*: all phenotypes except QTLs for novel lncRNA; limited to original CoS that contained a novel lncRNA QTL phenotype together with at least one non-nove-lncRNA QTL phenotype.

For each eligible GWAS-QTL CoS, a QTL phenotype was counted as recovered if a robust re-fit in the same tissue and LD block still linked that phenotype QTL to the GWAS trait at the same locus. Loci were matched with the same rules used for cross-tissue aggregation. An independent gene-GWAS colocalization elsewhere in the same block was not counted. Each original CoS was then classified as fully recovered (all original QTL phenotypes recovered), partially recovered (some but not all QTL phenotypes recovered) or lost (no QTL phenotypes recovered).

### Discovery of GWAS-QTL colocalizations with phenotype subsets

To test whether joint multi-trait modeling changes discovery of GWAS-QTL colocalizations, we re-analyzed all LD-block regions in a single tissue (whole blood) under two restricted designs, using the same inclusion filters, within-set purity, and NPC and *p*-value cutoffs as the main joint model:

● Protein-coding only: protein-coding expression and splicing phenotypes in the ±1 Mb gene window were modeled jointly with GWAS, and non-protein-coding QTL phenotypes were omitted.
● *Single-phenotype*: each QTL phenotype with eGene or sGene FDR q < 0.05 was modeled separately with each GWAS trait. The single-phenotype protein-coding subset was defined by restricting to single-phenotype models from protein-coding genes.

Robust QTL-GWAS CoS from the joint, protein-coding-only, and single-phenotype analyses were then matched across analyses with the same rules used for cross-tissue aggregation. We considered any QTL-GWAS CoS (GWAS *p* < 5.7*10^-9^) discovered in at least one analysis.

## Declaration of generative AI and AI-assisted technologies in the manuscript preparation process

During the preparation of this work, the authors used Cursor for assistance with code development and data analysis workflows, and Claude for assistance with manuscript editing. The authors reviewed and edited the output as needed and take full responsibility for the content of the published article.

