## Supplemental Figures for "Updated GTEx resource expands the catalog of lncRNA QTLs across human tissues"

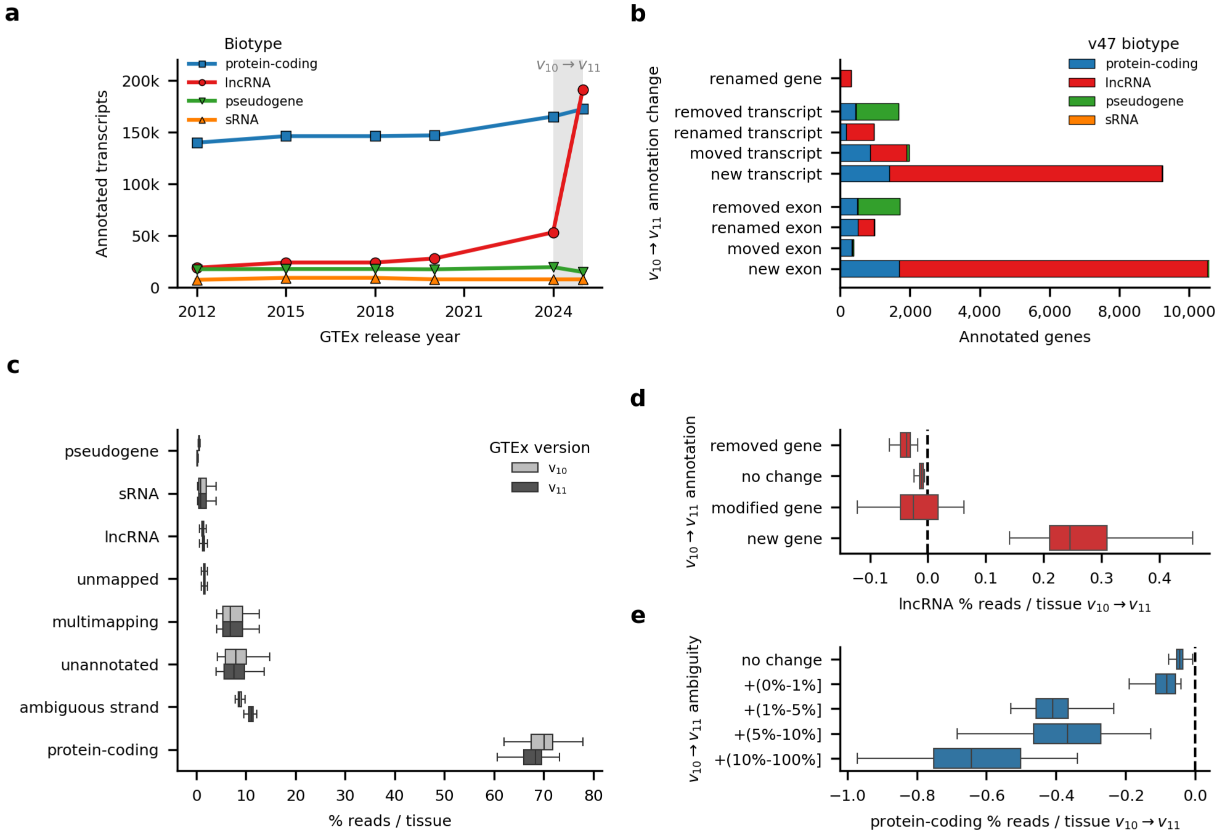


**Supplementary Figure 1 | Annotation change and quantification impact from GTEx v10 to v11**

a. Number of transcripts annotated for each gene biotype in the GENCODE reference used by GTEx releases over time. Shaded area is the previous GTEx release (v10) to this release (v11). lncRNA transcript annotations increase from 53,009 in v10 to 191,106 in v11.

b. Numbers of genes with gene-, transcript-, or exon-level annotation changes between GENCODE v39 and v47, stratified by change class (reassigned gene; removed, reassigned, moved, or new transcript/exon) and stacked by v47 biotype. Transcript and exon bars are among genes with modified or new transcripts; reassigned classes include genes with reassigned identifiers.

c. Percentage of STAR-assigned reads per tissue mapping to each biotype or STAR category (ambiguous strand, multimapping, unannotated, unmapped) in GTEx v10 versus v11.

d. Tissue-level change (v11 − v10) in the percentage of reads assigned to lncRNA genes, stratified by pooled gene-change categories (removed gene; no change; modified gene, pooling modified transcript, new transcript, and reassigned gene; new gene). New lncRNA genes account for most of the gain in lncRNA read share.

e. Tissue-level change (v11 − v10) in the percentage of reads assigned to protein-coding genes, stratified by the increase in each gene’s overlapping/ambiguous sequence fraction from v39 to v47 (genes with decreased ambiguity excluded). Larger ambiguity increases are associated with larger decreases in protein-coding read share.

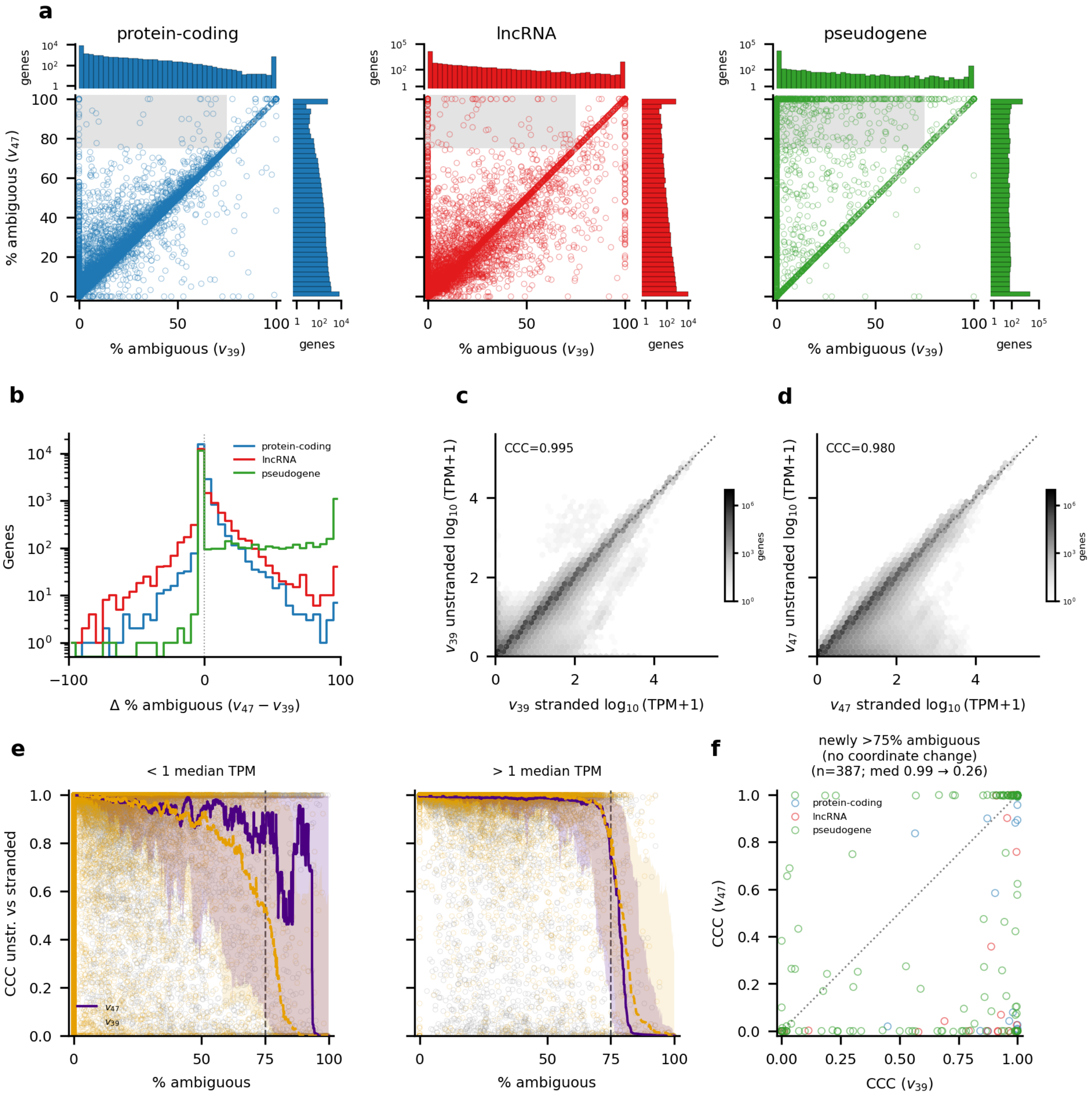


**Supplementary Figure 2 | Concordance of stranded and unstranded dGTEx quantification by annotation version**

a. Joint distribution of the fraction of exonic sequence that overlaps another gene (% ambiguous) in GENCODE v39 versus v47 for protein-coding, lncRNA, and pseudogene genes (each gene is a point; marginal histograms show distribution in each version individually). Grey shading marks genes that newly become highly ambiguous in v47 (>75% ambiguous in v47, ≤75% in v39).

b. Distribution of the change in % ambiguous (v47−v39) by biotype. Overall, most genes show little change. Although ambiguity can increase or decrease with the updated annotation, increased ambiguity is more common, reflecting addition of thousands of new genes, some of which overlap previously annotated genes.

c. Hexbin density of sample×gene pairs comparing v39 stranded versus v39 unstranded dGTEx RNA-SeQC $\log_{10}$(TPM+1) for protein-coding, lncRNA, and pseudogene genes. Overall Lin’s concordance correlation coefficient (CCC) across pooled sample×gene pairs is indicated (CCC = 0.995).

d. Same as (c) for v47 stranded versus v47 unstranded quantification dGTEx RNA-SeQC log10(TPM+1). Genome-wide concordance remains high under the updated annotation (CCC = 0.980).

e. Per-gene Lin’s CCC (across samples) between matched stranded and unstranded TPM versus % ambiguous exonic sequence, colored by GENCODE version and stratified by stranded median TPM < 1 (left) vs TPM > 1 (right). Each point is an individual gene; line and ribbon are rolling median and IQR. Vertical dashed line marks 75% ambiguous. Lowly expressed genes have noisy quantifications and are more discordant across ambiguity levels. For genes with median TPM > 1, concordance remains high until ~75% ambiguity, then falls sharply.

f. Each point is a gene with unchanged annotation coordinates between versions that newly become highly ambiguous in v47 (n=387 genes with >75% ambiguous in v47, ≤75% in v39), per-gene CCC across samples is plotted for stranded vs unstranded using GENCODE v39 versus v47. Points are colored by biotype, diagonal is y=x. Most newly highly ambiguous genes have lower concordance quantified with v47 than with v39.

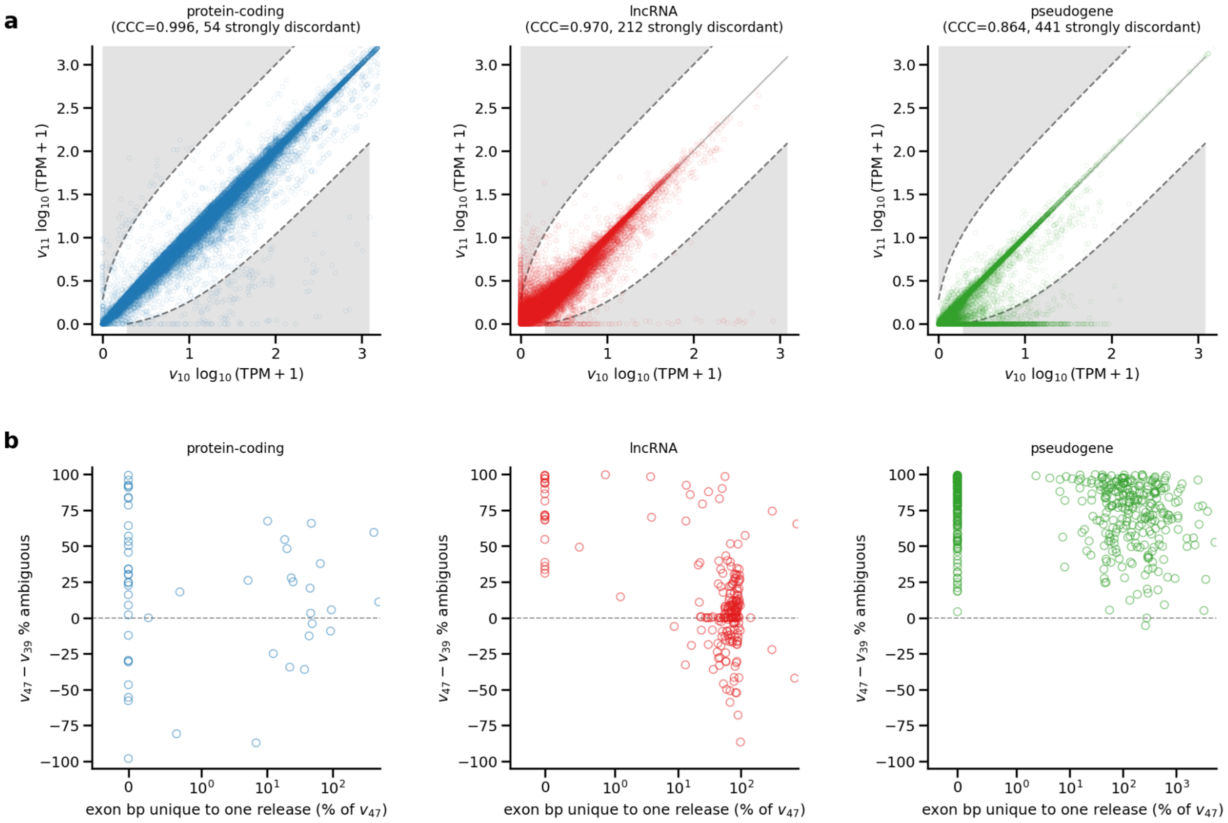


**Supplementary Figure 3 | Concordance of GTEx v10 and v11 expression by biotype**

a. Per gene × tissue median TPM (across samples in the tissue) in v10 versus v11, stratified and colored by v11 biotype (protein-coding, lncRNA, pseudogene). Each point is the median expression for one gene annotated in both GENCODE releases in a given tissue. Axes are $\log_{10}(\mathrm{TPM}+1)$. Shaded regions mark strong expression discordance (≥10-fold between releases after a 0.1 TPM pseudocount: $|\log_{10}((\mathrm{TPM}_{v11}+0.1)/(\mathrm{TPM}_{v10}+0.1))| \geq 1$); dashed curves show the corresponding fold-change boundaries (curved on these axes) and a solid line marks y=x. Panel titles report Lin’s concordance correlation coefficient (CCC) on $\log_{10}(\mathrm{TPM}+1)$ and the number of unique genes with ≥1 strongly discordant tissue. Concordance is high overall for protein-coding genes (CCC = 0.996), but 54 are strongly discordant. Many lncRNAs (CCC = 0.970; 212 strongly discordant) and especially pseudogenes (CCC = 0.864; 441 strongly discordant) are strongly discordant.

b. For each strongly discordant gene from (a), the change in percent ambiguous exon base pairs (v47 − v39, % of total exon bp in the version that are ambiguous) versus the exon bp unique to one release (plotted as % of v47 exon bp). Strongly discordant genes of all biotypes generally show either annotation change, ambiguity change, or both.

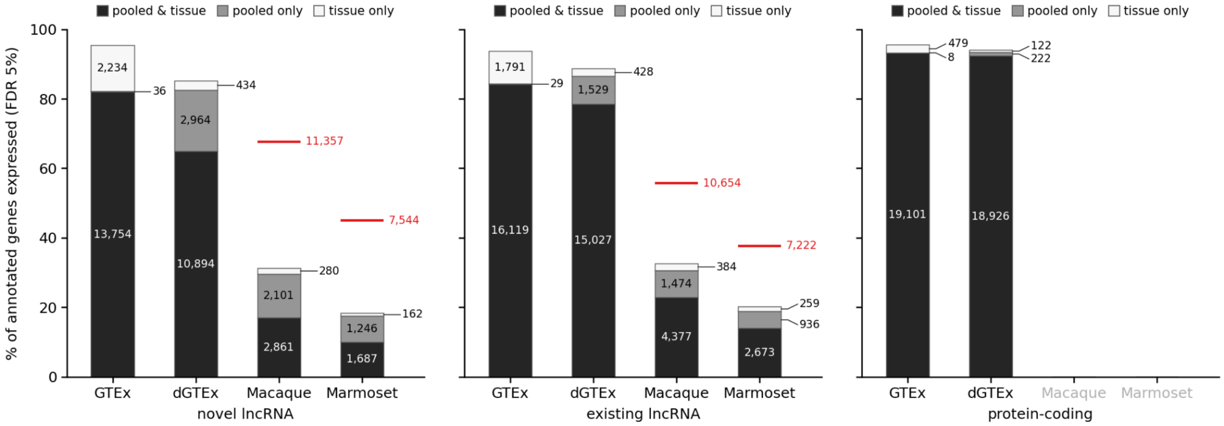


**Supplementary Figure 4 | Expression over intergenic null in pooled and tissue cohorts**

Fraction of annotated genes in a given biotype expressed at FDR 5% versus intergenic null for novel lncRNA (left), existing lncRNA (middle) and protein-coding genes (right) across GTEx, dGTEx, and Macaque and Marmoset (NHP-dGTEx). Counts indicate the number of genes in each category. Bar color indicates if genes are significantly expressed in a pooled cohort (all samples in the dataset), in a tissue cohort (samples only of that tissue, for tissues with $n \geq 10$ samples) or both. For Macaque and Marmoset, the red line marks the fraction of annotated human genes that have an ortholog in that species; expression bars are reported as the fraction of human annotated genes with a called-expressed ortholog. Orthologs are annotated for lncRNAs specifically, so protein-coding expression in Macaque and Marmoset is not included.

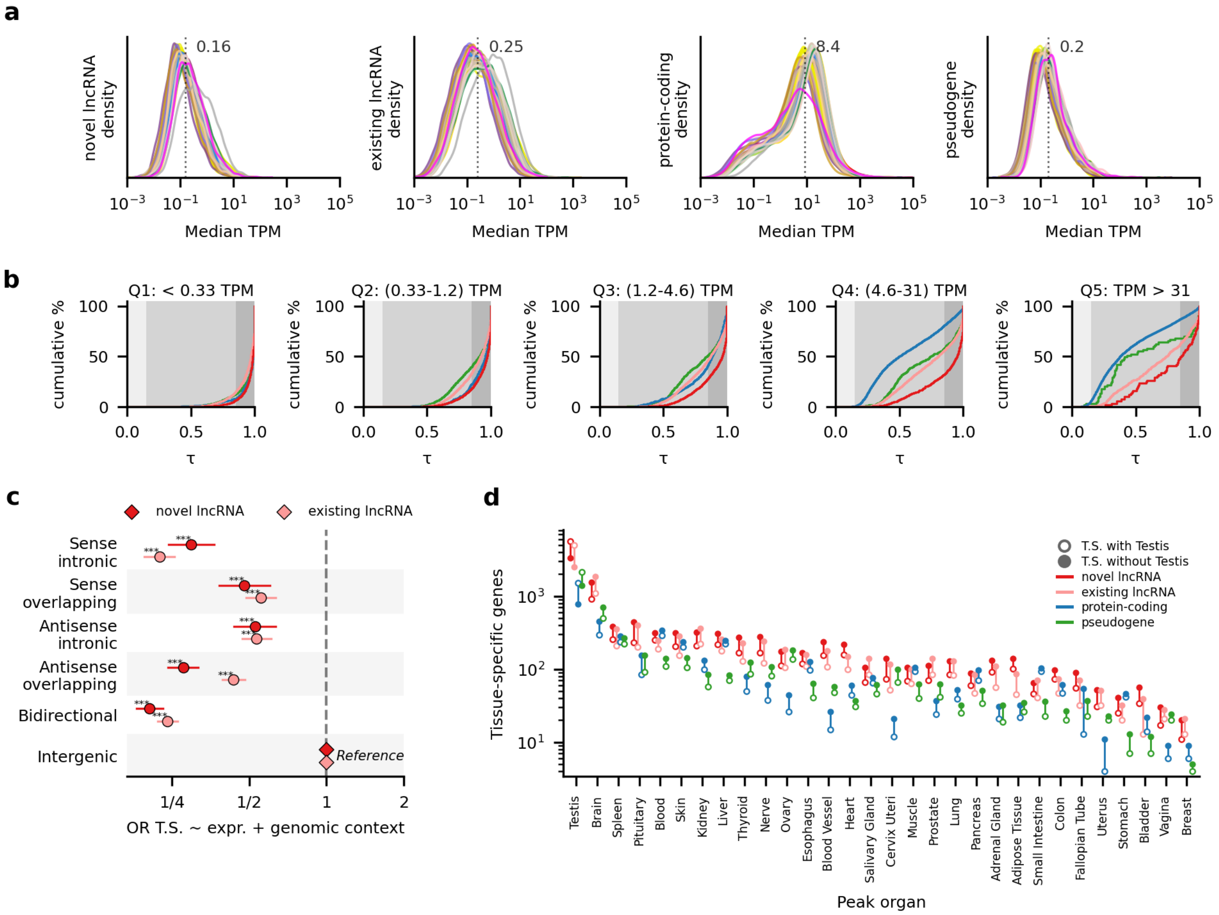



**Supplementary Figure 5 | lncRNA expression level and tissue specificity**

a. Distribution of each gene’s median TPM across samples within each tissue, one panel per biotype (novel lncRNA, existing lncRNA, protein-coding, and pseudogene). The vertical dotted line marks the median of per-tissue medians. Novel lncRNAs are expressed at lower levels than other biotypes.

b. Cumulative $\tau$ distributions stratified by max-expression quintile (Q1-Q5) for novel and existing lncRNAs, protein-coding genes, and pseudogenes. Shaded bands mark housekeeping ($\tau \leq 0.15$), midrange ($0.15 < \tau \leq 0.85$), and tissue-specific ($\tau > 0.85$) ranges. Within each expression bin, novel lncRNAs remain more tissue-specific than existing lncRNAs and protein-coding genes, with the strongest specificity in the lowest expression quintiles.

c. Odds ratios for tissue specificity (T.S.: $\tau > 0.85$) by lncRNA genomic context for novel and existing lncRNAs, adjusted for expression (expr: $\log_{10}(\text{max TPM} + 1)$). Intergenic lncRNAs are the reference (diamond), and are most likely to be tissue-specific for both novel and existing lncRNAs. Points, logistic-regression odds ratios (ORs); error bars, 95% CIs; asterisks, two-sided Wald $p$ (* $p < 0.05$; ** $p < 0.01$; *** $p < 0.001$).

d. Counts of tissue-specific (T.S.: $\tau > 0.85$) genes by highest median-expressed organ for novel lncRNA, existing lncRNA, protein-coding, and pseudogene. For each organ and biotype, open and filled points show counts before vs after testis rescue: genes whose highest-median expressed organ is testis but that remain tissue-specific when testis is excluded are reassigned to their highest median expressed non-testis organ.

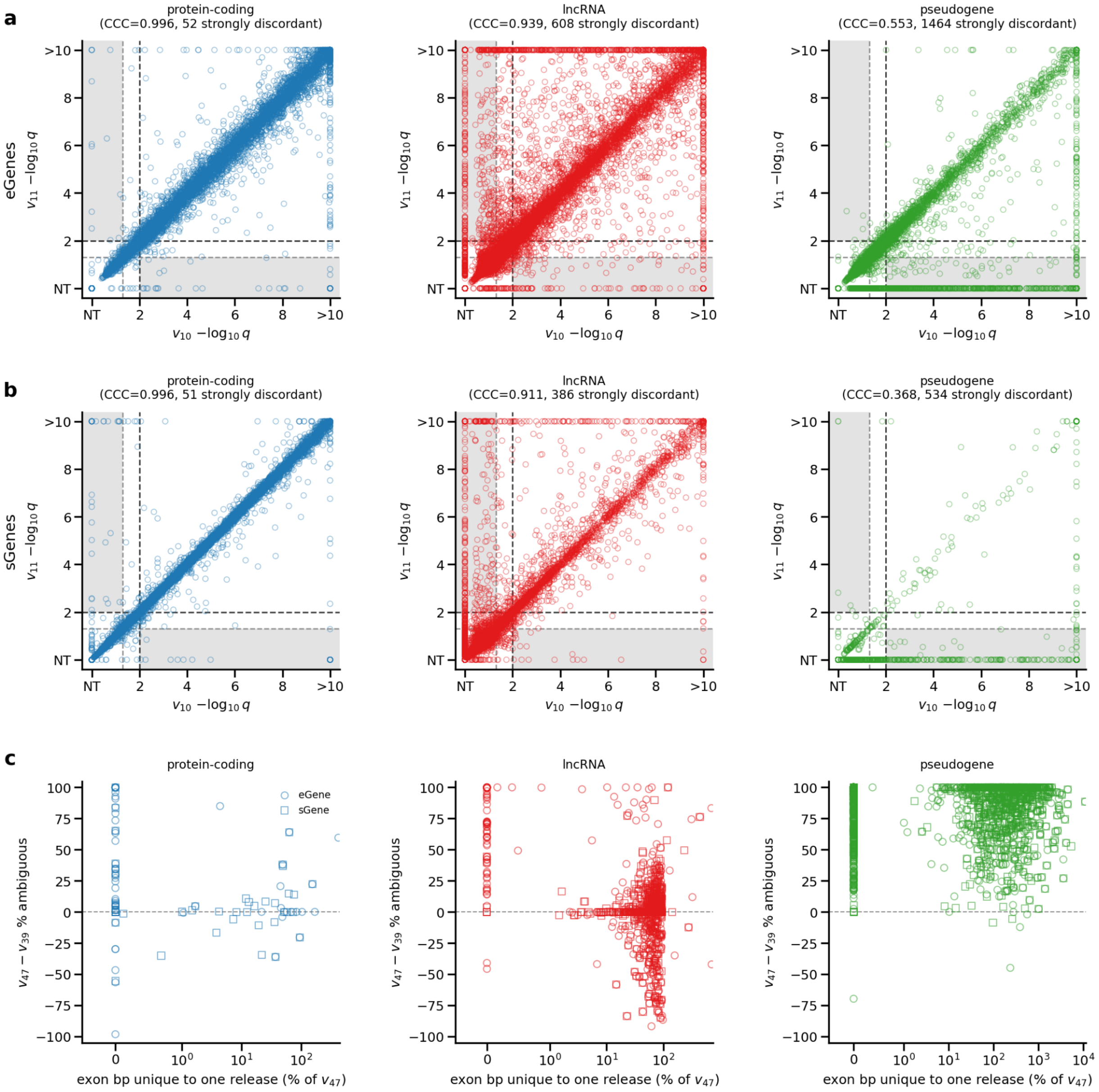


**Supplementary Figure 6 | Concordance of GTEx v10 and v11 QTL significance by biotype**

a. Per-gene eGene $-\log_{10} q$ in v10 versus v11, stratified and colored by v11 biotype (protein-coding, lncRNA, pseudogene). Each point is one gene annotated in both GENCODE releases. The minimum q across tissues for that gene is plotted. Untested genes are assigned $q = 1$ and plotted at NT (not tested; typically failed QTL QC filters); $-\log_{10} q$ values above 10 are clipped. Dashed lines mark $q = 0.05$ and $q = 0.01$; shaded areas are those with strong discordance in eGene calls ($q < 0.01$ in one version and $q \geq 0.05$ in the other). Panel titles report Lin’s concordance correlation coefficient (CCC) on $-\log_{10} q$ and the number of strongly discordant genes. Concordance is high overall for protein-coding genes (CCC = 0.996), but 52 are strongly discordant. Many pseudogenes and lncRNAs are strongly discordant.

b. Same as (a) for sGenes (minimum q across splicing phenotypes and tissues is plotted). Concordance is high overall for protein-coding genes (CCC = 0.996), but 51 are strongly discordant. lncRNA sGene concordance is high for the biotype overall (CCC=0.911), but 386 genes are strongly discordant. Pseudogene sGene concordance is lower (CCC=0.368).

c. For each strongly discordant eGene (circles) or sGene (squares) from (a-b), the change in percent ambiguous exon base pairs (v47 − v39, % of total exon bp in the version that are ambiguous) versus the exon bp unique to one release (plotted as % of v47 exon bp). Strongly discordant genes of all biotypes generally show either annotation change, ambiguity change, or both.

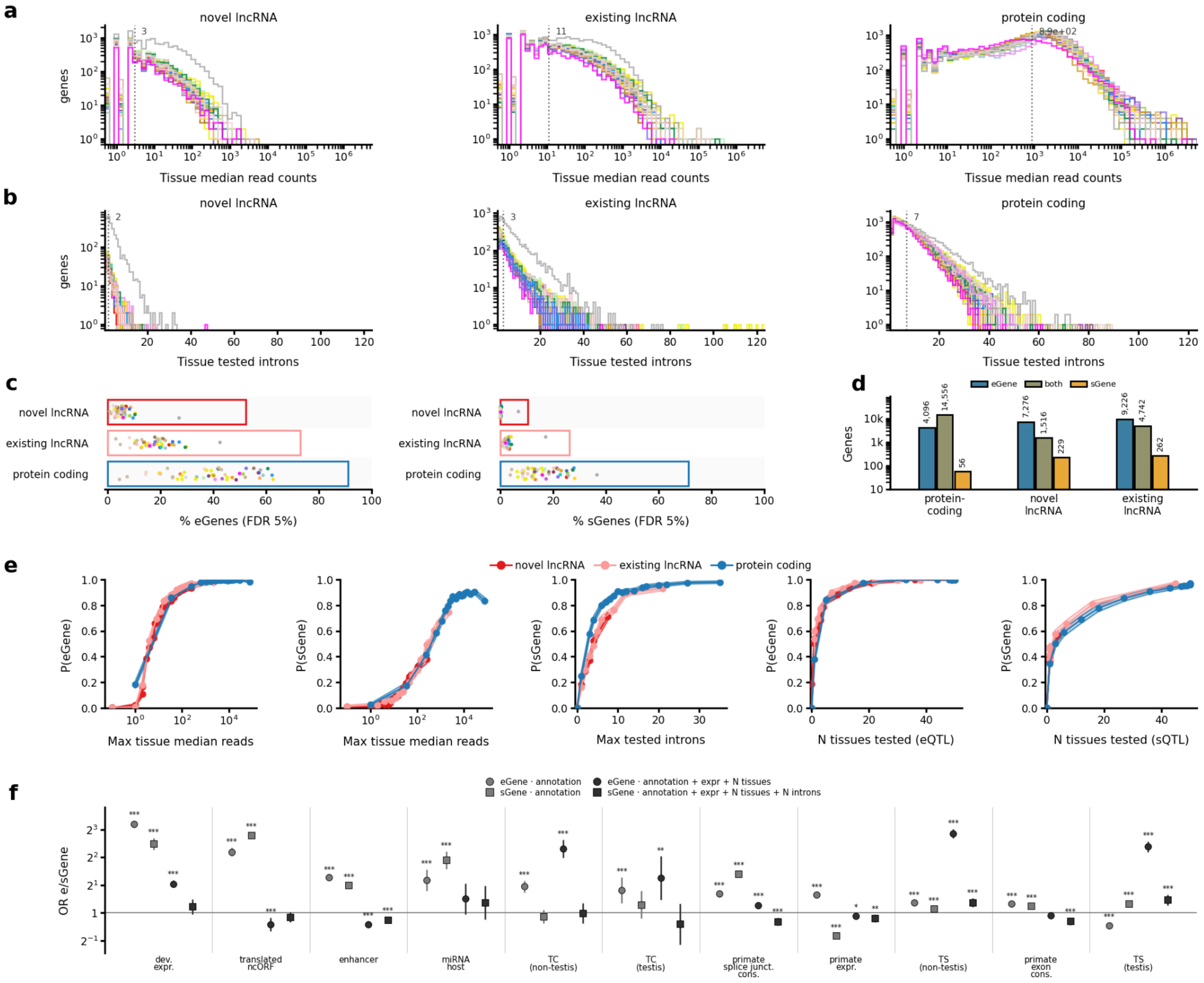


**Supplementary Figure 7 | QTL ascertainment and eGene/sGene annotation odds.**

a. Distributions of median RNA-seq read counts for novel lncRNA, existing lncRNA, and protein-coding genes. Genes with median read count 0 are omitted. Lines are per-tissue distributions, colored by GTEx tissue. Dotted vertical line is median of per-tissue medians (novel lncRNA = 3; existing lncRNA = 11; protein-coding = $8.9*10^2$). Novel lncRNAs are expressed at lower levels than existing lncRNAs and protein-coding genes.

b. Distributions of the number of tested intron phenotypes for novel lncRNA, existing lncRNA, and protein-coding genes. Genes with median tested intron count 0 are omitted. Lines are per-tissue distributions, colored by GTEx tissue. Dotted vertical line is median of per-tissue medians (novel lncRNA = 2; existing lncRNA = 3; protein-coding = 7). Fewer splicing phenotypes are tested for lncRNAs, particularly novel lncRNAs, than for protein-coding genes.

c. Percentage of genes that are eGenes or sGenes (FDR 5%), by biotype (novel lncRNA, existing lncRNA, protein-coding). Dots are per-tissue single-tissue rates, colored by GTEx tissue. Outline bars are the rate across all tissues, with the edge colored by biotype. Novel lncRNAs are mapped as eGenes and sGenes less often than previously annotated lncRNAs (eGenes: 52% versus 73%, sGenes: 10% versus 26%).

d. Unique genes that are e/sGenes (FDR 5%), by biotype and QTL modality. Bars are eGene-only, both eGene and sGene, or sGene-only.

e. Gene-level probability a gene is an eGene or sGene in any tissue (FDR 5%) versus maximum median read counts in any tissue, maximum number of tested introns in any tissue, number of tissues eQTL-tested, or number of tissues sQTL-tested, stratified by biotype. Points are means in 20 equal-frequency bins; shaded bands are Wald 95% CIs for the binomial proportion. e/sGene rate increases with expression, intron number, and QTL ascertainment but is largely similar across biotypes at matched expression or tissue number.

f. Logistic odds ratios for any-tissue eGene (circles) or sGene (squares) status among annotated lncRNAs. Grey points are one-at-a-time annotation models; dark points are joint models across all annotations and additionally including expression (as $\log_{10}(\text{TPM} + 1)$ where TPM is the maximum median tissue TPM in any tissue), and number of splicing phenotypes for sGenes ($\log_{10}$ maximum tested introns in any tissue) as covariates. Points, logistic-regression odds ratios (ORs); error bars, 95% CIs; asterisks, two-sided Wald p (* $p < 0.05$; ** $p < 0.01$; *** $p < 0.001$).

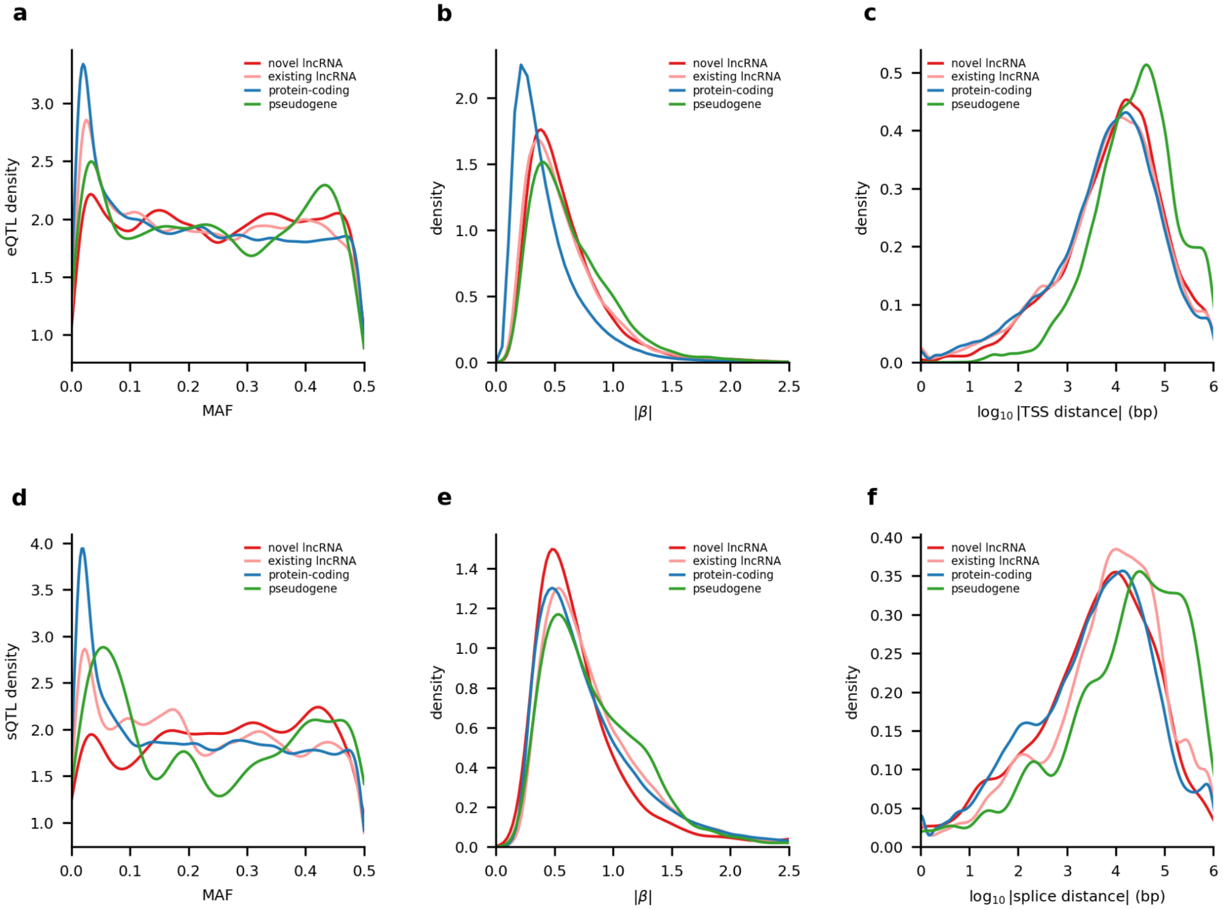


**Supplementary Figure 8 | Allele frequency, effect size, and lead-variant distance of cis-QTLs**

a. Densities of minor allele frequency (MAF) for SuSiE eQTL credible-set lead variants (highest-PIP variant per c.s.), pooled across tissues and stratified by biotype (novel lncRNA, existing lncRNA, protein-coding, and pseudogene).

b. Densities of absolute normalized effect size ($|\beta|$) for SuSiE eQTL c.s. lead variants.

c. Densities of absolute genomic distance from the SuSiE eQTL c.s. lead variant to the nearest transcript TSS of the same gene.

d. Densities of MAF for SuSiE sQTL c.s. lead variants.

e. Densities of absolute normalized effect size ($|\beta|$) for SuSiE sQTL c.s. lead variants.

f. Densities of absolute genomic distance from the SuSiE sQTL c.s. lead variant to the nearer end of the LeafCutter intron phenotype.

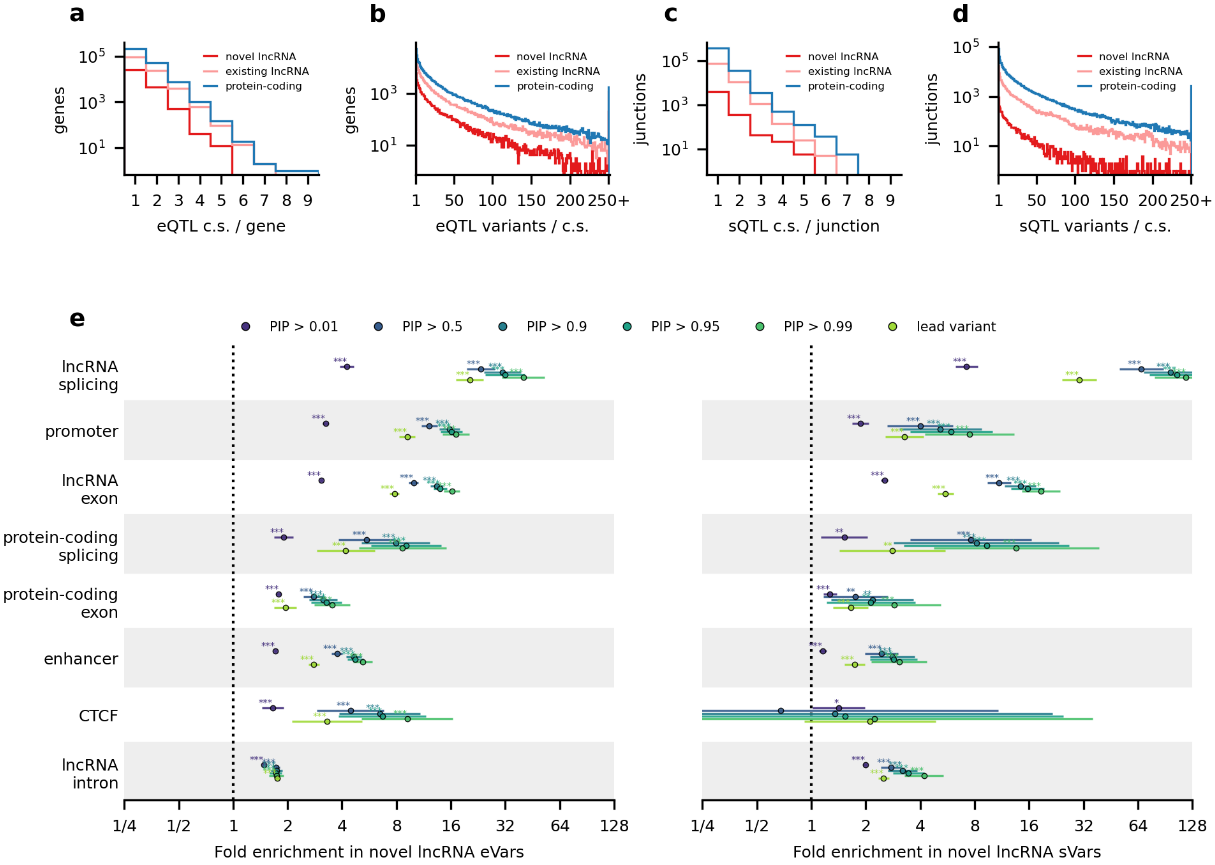


**Supplementary Figure 9 | Fine-mapping and annotation enrichment**

a. Number of SuSiE fine-mapped eQTL credible sets (c.s.) per gene, pooled across all tissues and stratified by biotype (novel lncRNA, existing lncRNA, protein-coding).

b. Number of variants per eQTL c.s., pooled across tissues and stratified by biotype as in (a). Counts ≥250 are binned as 250+.

c. Number of SuSiE sQTL c.s. per junction, pooled across all tissues and stratified by biotype as in (a).

d. Number of variants per sQTL c.s., pooled across all tissues and stratified by biotype as in (a). Counts ≥250 are binned as 250+.

e. Fold enrichment of functional annotations among novel lncRNA eQTL (left) and sQTL (right) variants across SuSiE fine-mapping posterior inclusion probability (PIP) thresholds (PIP > 0.01, 0.5, 0.9, 0.95, 0.99), or SuSiE c.s. lead variants. Points, Firth odds ratios (ORs) with allele frequency as a covariate; error bars, 95% CIs; asterisks, two-sided Wald p (* $p < 0.05$; ** $p < 0.01$; *** $p < 0.001$). Variant selection at higher PIP yields higher enrichment effect sizes. SuSiE lead variants do not yield enrichments as high as PIP thresholds.

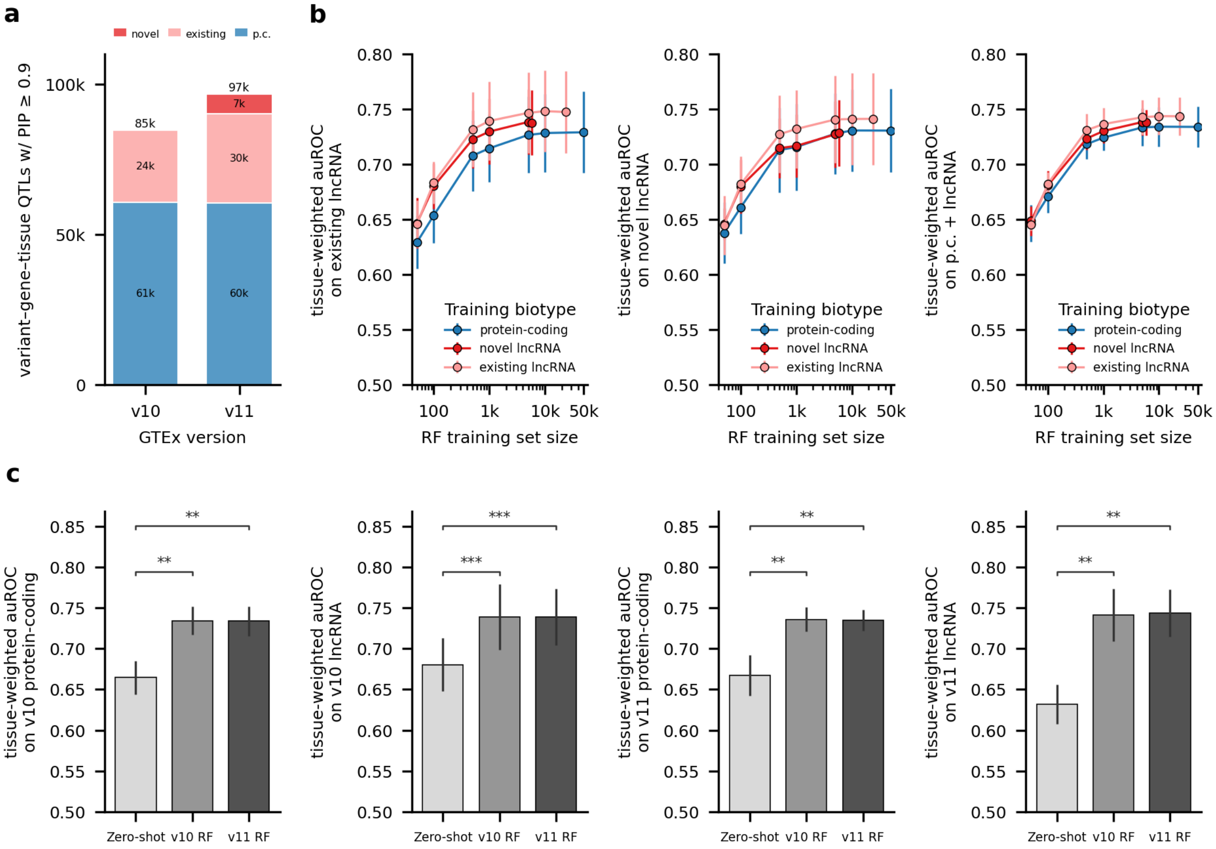


**Supplementary Figure 10 | AlphaGenome prediction of fine-mapped eQTL variants.**

a. High confidence QTL training set size (variant-gene-tissue sets) for GTEx v10 versus v11. Bars are colored by biotype of the QTL gene, protein-coding (p.c.), existing lncRNA, or novel lncRNA. v11 adds novel lncRNA QTLs and expands existing lncRNA QTLs relative to v10.

b. Tissue-weighted auROC versus training set size for random-forest (RF) models trained on v11 QTL targets from one biotype (color) and evaluated on held-out chromosome-fold QTL targets of existing lncRNA, novel lncRNA, or pooled protein-coding + lncRNA (protein-coding holdout learning curve in Figure 3f). Points, mean auROC ± fold-level 95% CI across five chromosome folds. Models trained on lncRNA QTLs transfer to held-out QTLs at performance comparable to protein-coding-trained models across biotypes, consistent with shared sequence features of fine-mapped eQTL variants across biotypes.

c. Tissue-weighted auROC for zero-shot AlphaGenome scoring, v10-supervised RF, and v11-supervised RF on held-out chromosome-fold cohorts of v10 protein-coding, v10 lncRNA, v11 protein-coding, and v11 lncRNA QTL targets. Bars, mean auROC ± fold-level 95% CI across five chromosome folds; asterisks, two-sided paired t-test across folds (*, $p < 0.05$; **, $p < 0.01$; ***, $p < 0.001$; ****, $p < 0.0001$). Supervised models improve over zero-shot, but v11 does not significantly improve over v10, likely due to saturation of useful supervision at v10 label scales.

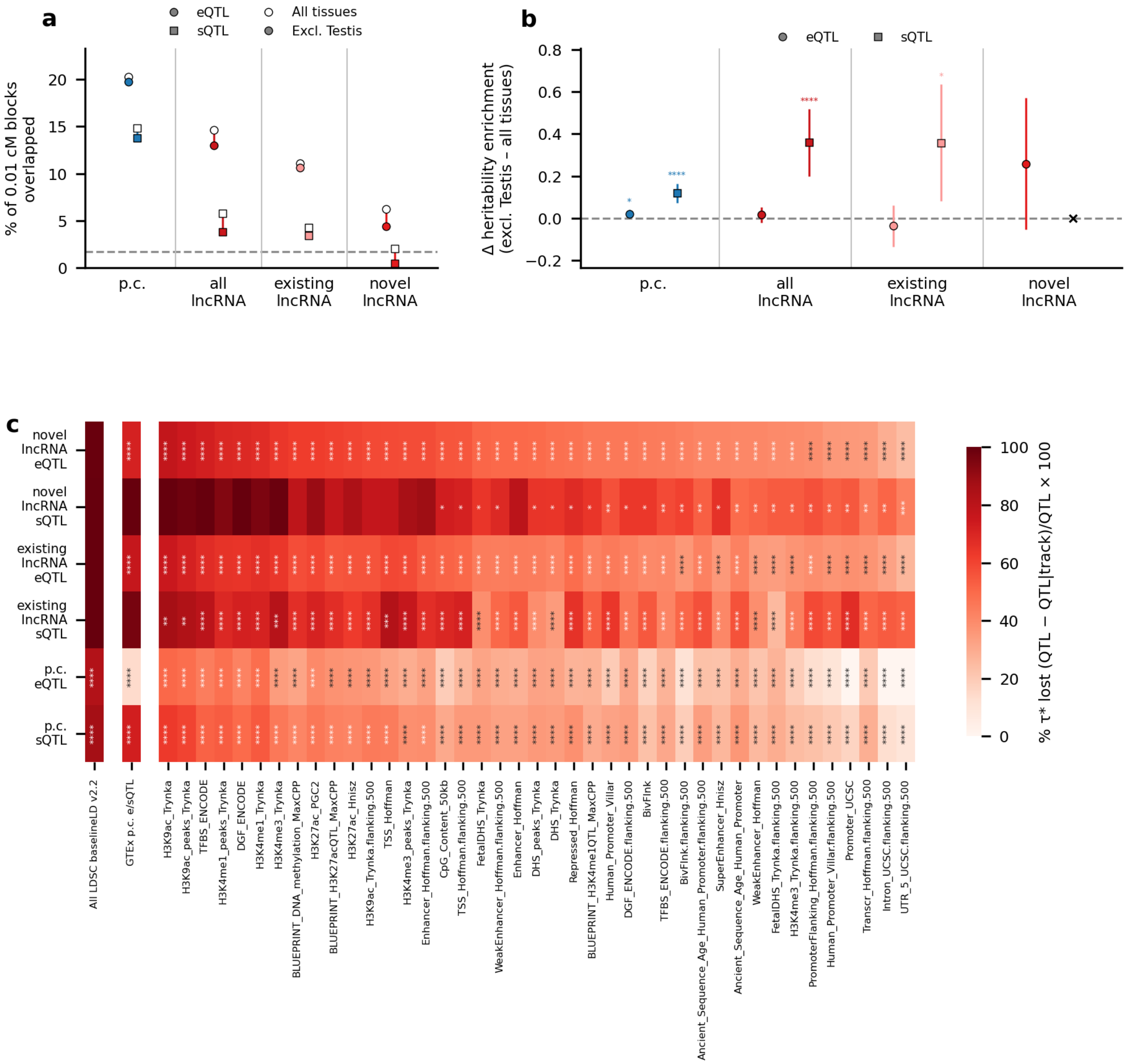


**Supplementary Figure 11 | S-LDSC annotation coverage, testis sensitivity, and attenuation of QTL heritability with baseline annotations.**

a. Percent of 0.01 centimorgan (cM) blocks overlapped by each annotation, stratified by biotype and QTL type (eQTL, circles; sQTL, squares), for annotations built from all tissues (open markers) versus all tissues excluding testis (filled, biotype-colored; paired points connected by a vertical line). Biotypes are protein-coding (p.c.), all lncRNA, existing lncRNA, and novel lncRNA. Dashed line, 1.7% of 0.01 cM blocks, the minimum for well-calibrated S-LDSC *p*-values in heritability enrichment analyses.[55] Because novel lncRNA sQTLs fall below this threshold (testis-excluded: 0.49%), they are not included in further S-LDSC analysis.

b. Meta-analyzed difference in stratified LD score regression (S-LDSC) heritability enrichment for the same biotypes and QTL types as (a), calculated as enrichment(excluding testis) − enrichment(all tissues). Points, inverse-variance-weighted (IVW) meta-analytic mean Δ enrichment across 87 GWAS traits; error bars, 95% confidence intervals (CIs). Dashed line, $\Delta = 0$. Asterisks denote two-sided IVW significance of Δ enrichment $\neq 0$ (*, $p < 0.05$; **, $p < 0.01$; ***, $p < 0.001$; ****, $p < 0.0001$). Black x, annotation omitted because 0.01 cM-block coverage is below the 1.7% threshold in (a). Positive values indicate higher enrichment after excluding testis; all remaining S-LDSC analyses exclude testis QTLs.

c. Meta-analyzed percent of conditional effect ($\tau^*$) lost with inclusion of each S-LDSC baseline track one at a time, calculated as $100 \times (\tau\_\text{QTL only} - \tau\_\text{QTL + baseline track}) / \tau\_\text{QTL only}$, for novel lncRNA, existing lncRNA, and protein-coding eQTL and sQTL annotations. Higher values indicate that more of the focal QTL conditional heritability is lost with the added track. The first column shows $\tau$ lost after conditioning on the full baselineLD v2.2 model (all tracks); the second column shows conditioning on GTEx protein-coding eQTL and sQTLs (p.c. e/sQTL). Remaining columns show individual baselineLD v2.2 baseline annotation tracks with ≥50% $\tau^*$ lost in at least one biotype-QTL class, ordered by $\tau^*$ lost for novel lncRNA eQTLs. Asterisks denote IVW meta-analysis significance of $\tau^* > 0$ (*, $p < 0.05$; **, $p < 0.01$; ***, $p < 0.001$; ****, $p < 0.0001$). Most lncRNA eQTL conditional heritability is accounted for by histone and other regulatory tracks, consistent with correlation with regulatory context.

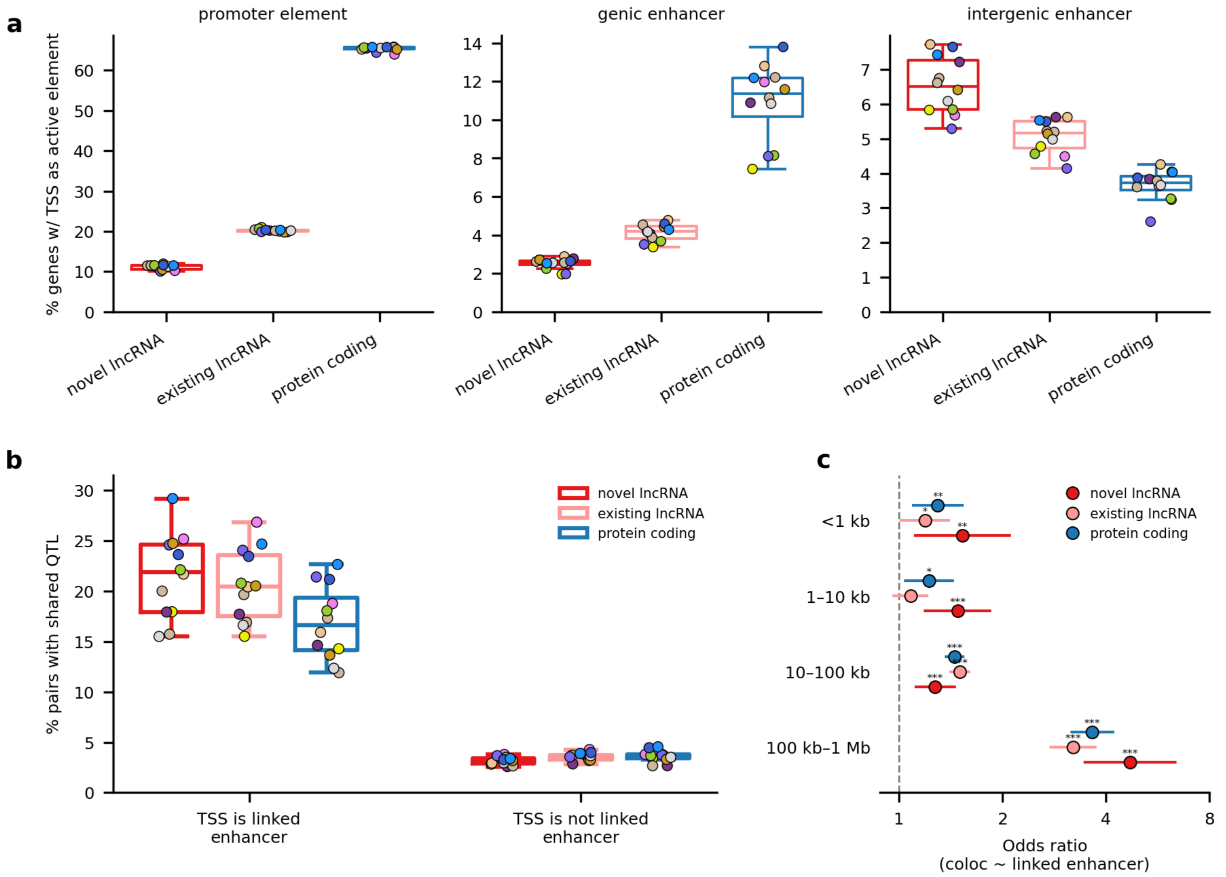


**Supplementary Figure 12 | Some novel lncRNAs mark previously annotated intergenic enhancers**

a. Per-tissue percentage of genes whose transcription start site (TSS; ±500 bp) overlaps an ENCODE-rE2G active element, stratified by element class (promoter, genic enhancer, intergenic enhancer) and biotype. Points are per tissue (n = 12 with tissue-matched E2G predictions) and colored by tissue. Box plots show median and interquartile range (IQR); whiskers, 1.5× IQR. Some novel lncRNA TSSs overlap intergenic enhancers (median 6.5% across tested tissues).

b. Per-tissue percentage of nearby gene-protein-coding pairs (TSS within 1 Mb) whose QTLs colocalize in a joint ColocBoost model, stratified by focal gene biotype and whether the focal gene’s TSS is predicted as an E2G enhancer linked to that protein-coding gene. Points are per tissue and colored by GTEx tissue. Box plots show median and interquartile range (IQR); whiskers, 1.5× IQR.

c. Odds ratios for QTL colocalization given a TSS-linked-enhancer, from logistic regression of colocalization status on linked-enhancer status fit separately by focal gene biotype and by TSS-TSS genomic distance bins (<1 kb, 1-10 kb, 10-100 kb, 100 kb-1 Mb). Points, logistic-regression odds ratios (ORs); error bars, 95% CIs; asterisks, two-sided Wald $p$ (* $p < 0.05$; ** $p < 0.01$; *** $p < 0.001$). Pairs with a TSS-linked-enhancer are more likely to colocalize, especially at longer distances.

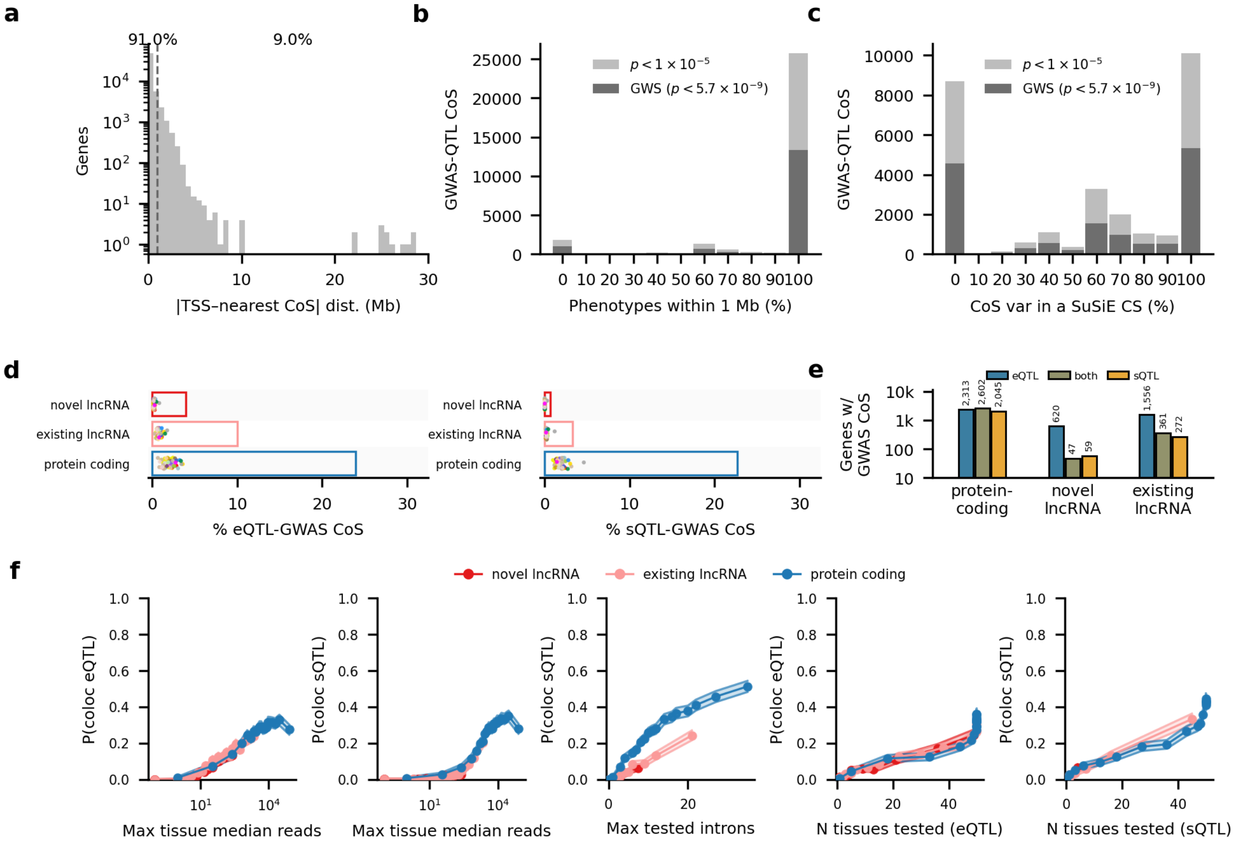



**Supplementary Figure 13 | GWAS-QTL CoS properties and discovery**

a. Distance from each QTL gene’s transcription start site (TSS) to the nearest ColocBoost CoS variant for GWAS-QTL CoS (GWAS $p < 10^{-5}$). Percentages are of genes whose nearest CoS variant is within (91.1%), or outside of (8.9%) the *cis* window (TSS ± 1 Mb). QTL phenotypes from genes with no CoS variant within TSS ± 1 Mb were discarded from the CoS in further analysis to match a 1 Mb *cis*-window definition.

b. Distribution of the fraction of QTL phenotypes in each GWAS-QTL CoS with a CoS variant within TSS ± 1 Mb. Color indicates subthreshold GWAS (GWAS $p < 10^{-5}$) and genome-wide significant GWAS (GWAS $p < 5.7*10^{-9}$). 6.1% of GWAS-CoS have all QTL genes outside the cis window; these CoS were entirely discarded. For CoS where only some genes were outside the *cis* window, only phenotypes from those genes were discarded.

c. Fraction of QTL phenotypes in each GWAS-QTL CoS with any ColocBoost CoS variant in a SuSiE 95% credible set for that phenotype, with the same GWAS p-value cutoffs as (b). 69.3% of CoS show some SuSiE overlap, but many loci recovered by ColocBoost are not fine-mapped by SuSiE.

d. Per-tissue percentage of genes with a GWAS-QTL CoS (GWAS $p < 10^{-5}$), by biotype. Dots are per-tissue single-tissue rates, colored by GTEx tissue. Outline bars are the rate across all tissues, with the edge colored by biotype. 4.2% of tested novel lncRNAs have a GWAS-eQTL CoS and 0.7% have a GWAS-sQTL CoS in some tissue.

e. Unique genes with a GWAS-QTL CoS (GWAS $p < 10^{-5}$), by biotype and QTL modality. Bars are eQTL-only, both eQTL and sQTL, or sQTL-only.

f. Gene-level probability of a GWAS-QTL CoS (GWAS $p < 10^{-5}$) versus maximum median expression in any tissue, maximum number of tested introns in any tissue, or number of tissues QTL-tested, stratified by biotype. Points are means in 20 equal-frequency bins; shaded bands are Wald 95% CIs for the binomial proportion. Colocalization rate increases with expression, intron number, and QTL ascertainment but is largely similar across biotypes at matched expression or tissue number.

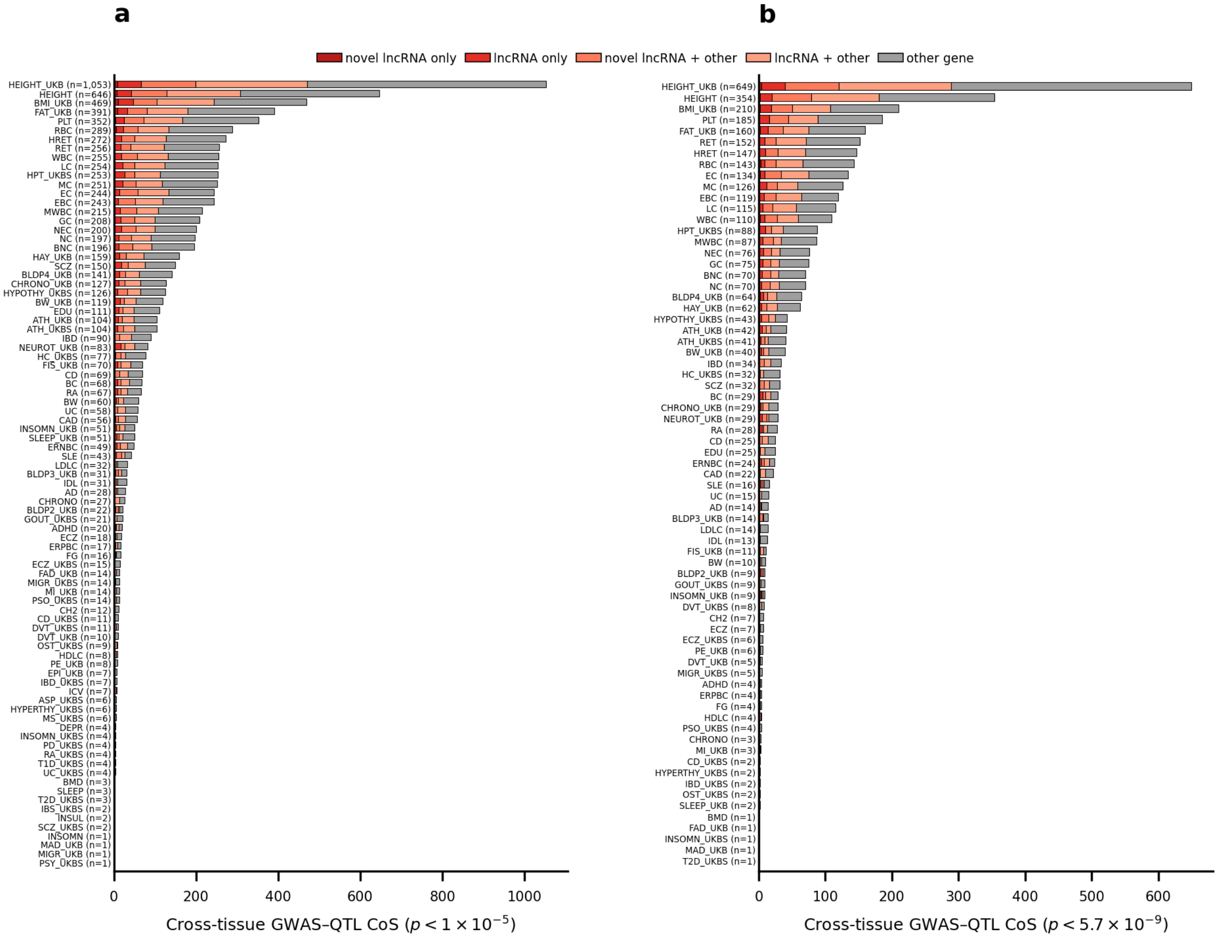


**Supplementary Figure 14 | Per-trait GWAS-QTL CoS by QTL biotype**

a. For each GWAS trait, bars show the number of cross-tissue ColocBoost GWAS-QTL CoS (GWAS $p < 10^{-5}$). Bars are colored by the biotypes of colocalized QTLs. Traits are labeled with abbreviations from Barbeira et al. 2021.

b. Same as (a) but for genome-wide significant loci ($p < 5.7*10^{-9}$).

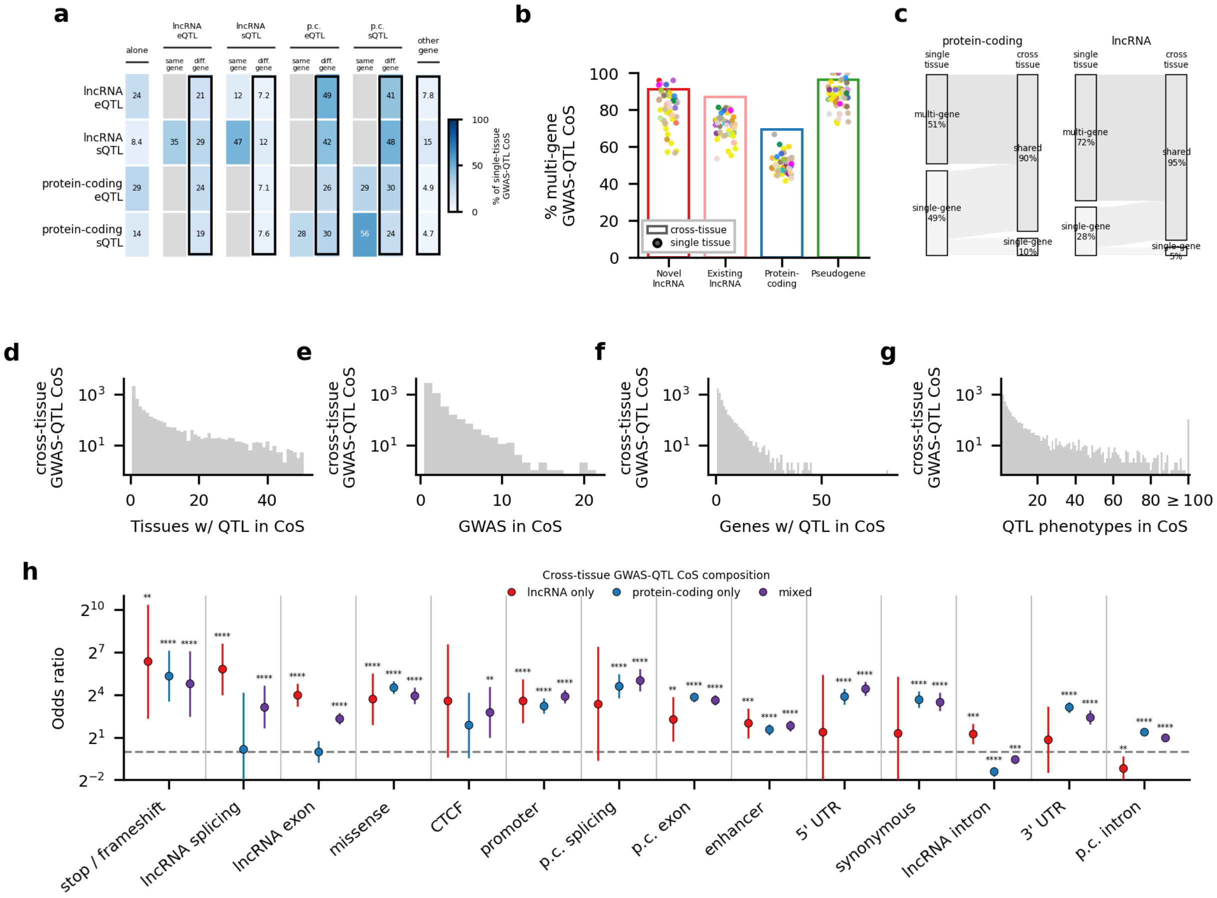


**Supplementary Figure 15 | Cross-tissue CoS composition and lead enrichment**

a. Co-occurrence of QTL biotypes among single-tissue GWAS-QTL CoS (GWAS $p < 10^{-5}$), concatenated across tissues. Rows are lncRNA eQTL, lncRNA sQTL, protein-coding eQTL, and protein-coding sQTL. Each cell is the percentage of CoS with that row biotype that also contain the column biotype. A CoS is counted in every column it matches, so a row can sum to more than 100. Other gene is CoS that contain a biotype other than protein-coding or lncRNA (i.e., pseudogene). Alone is CoS that contain only a single phenotype. Color, % of single-tissue GWAS-QTL CoS. Black outline, cells that count as multi-gene.

b. Percentage of GWAS-QTL CoS (GWAS $p < 10^{-5}$) that are multi-gene, by biotype. A CoS is multi-gene when it contains QTLs from two or more genes. Dots are per-tissue single-tissue rates, colored by GTEx tissue. Outline bars are cross-tissue rate, with the edge colored by biotype.

c. Flow of single-tissue GWAS-QTL CoS (GWAS $p < 10^{-5}$) into their cross-tissue locus for CoS that contain a protein-coding gene (left) and CoS that contain a lncRNA (right). A CoS with both is counted in both. Some CoS are single-gene in one tissue, but multi-gene in the merged cross-tissue locus.

d. Distribution of the number of tissues with a QTL in the CoS per cross-tissue GWAS-QTL CoS (GWAS $p < 10^{-5}$).

e. Distribution of the number of GWAS per cross-tissue GWAS-QTL CoS (GWAS $p < 10^{-5}$).

f. Distribution of the number of genes with a QTL in the CoS per cross-tissue GWAS-QTL CoS (GWAS $p < 10^{-5}$).

g. Distribution of the number of QTL phenotypes per cross-tissue GWAS-QTL CoS.

h. VEP annotation enrichment of GWAS-QTL CoS (GWAS $p < 5.7*10^{-9}$) lead variants from cross-tissue CoS, stratified by cross-tissue GWAS-QTL CoS composition (lncRNA only, n = 397; protein-coding only, n = 2,921; mixed, n = 4,222), versus non-colocalized variants in the *cis* windows of the corresponding biotype(s), with allele frequency as a covariate. Points, logistic-regression odds ratios; error bars, 95% CIs; y-axis, odds ratio on a $\log_2$ scale, sorted by the lncRNA-only odds ratio. Asterisks, two-sided Wald p (*, $p < 0.05$; **, $p < 0.01$; ***, $p < 0.001$; ****, $p < 0.0001$).

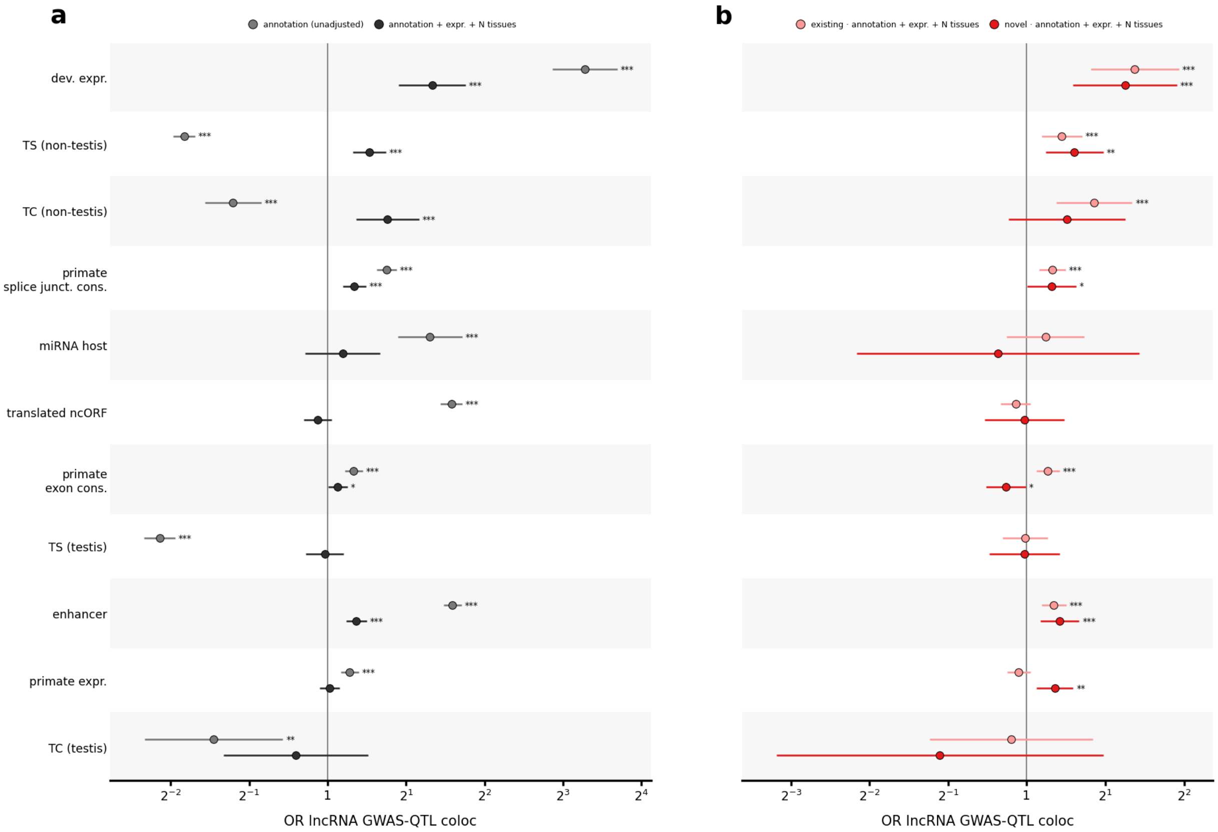



**Supplementary Figure 16 | Annotation enrichments for lncRNA GWAS-QTL colocalization.**

a. Logistic odds ratios (ORs) for membership of annotated lncRNAs in a GWAS-QTL CoS (GWAS $p < 10^{-5}$), comparing odds with and without adjustment for ascertainment confounders as covariates: numbers of tissues tested for eQTL and sQTL, and expression as $\log_{10}(\text{TPM} + 1)$ where TPM is the maximum median tissue TPM. Categories are ordered as in Fig. 4e. Points, ORs; error bars, 95% CIs; asterisks, two-sided Wald p (* $p < 0.05$; ** $p < 0.01$; *** $p < 0.001$).

b. Same as (a) for ascertainment-adjusted models stratified by existing versus novel lncRNAs.

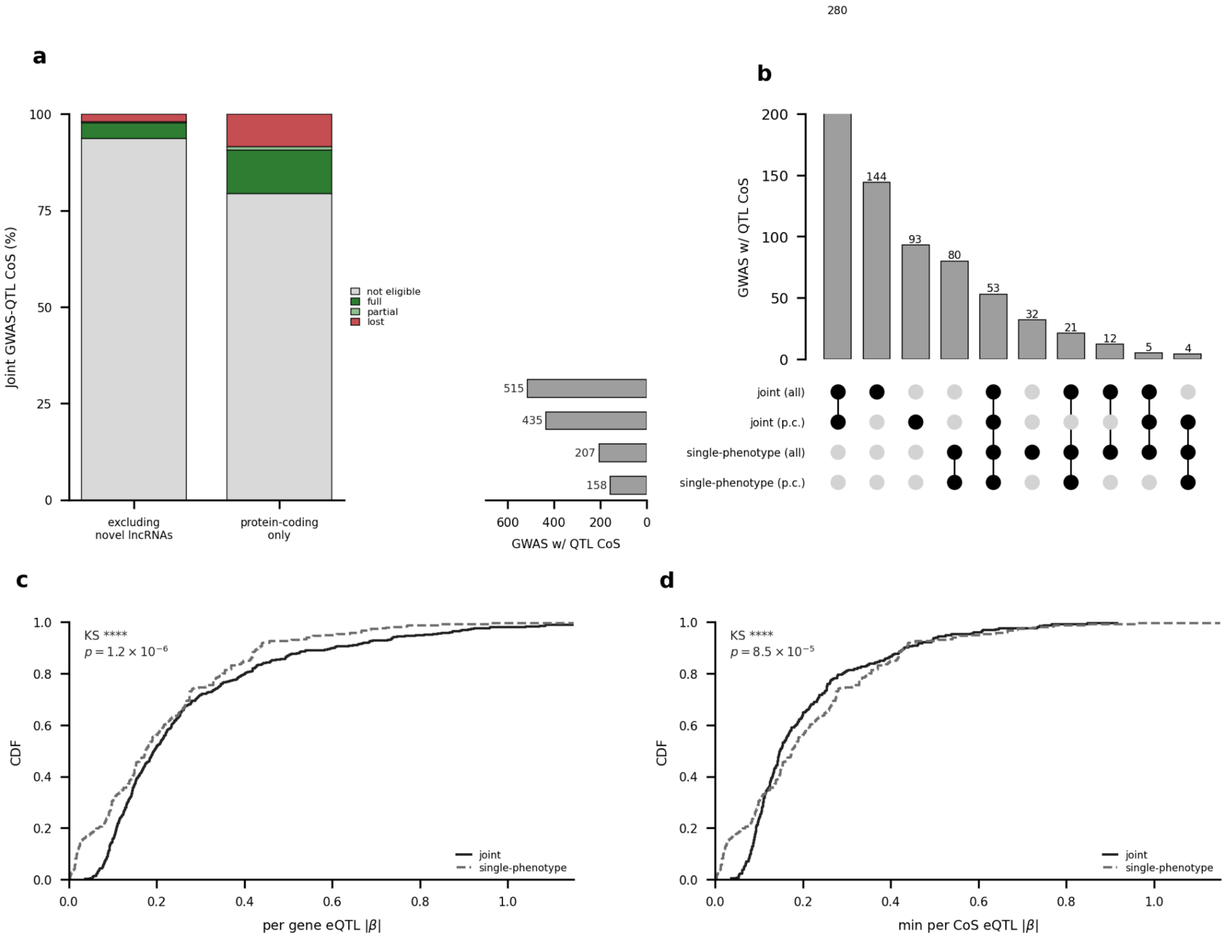


**Supplementary Figure 17 | GWAS-QTL colocalizations for restricted-phenotype models**

a. Recovery of GWAS-QTL CoS (GWAS $p < 5.7*10^{-9}$) discovered with an all-gene joint ColocBoost model for two restricted phenotype ColocBoost models: excluding novel lncRNA or protein-coding only (Methods). Bars are colored by whether the GWAS-QTL CoS was fully recovered, partially recovered, lost, or not eligible to be tested in the restricted phenotype model.

b. Discovery of QTL-GWAS CoS (GWAS $p < 5.7*10^{-9}$) by four ColocBoost model configurations in whole blood: joint (all genes), joint (protein-coding only), single-phenotype (all genes), and single-phenotype (protein-coding). QTL-GWAS CoS were matched across models (Methods). Left bars show the number of QTL-GWAS CoS for each model, upper bars show the number of QTL-GWAS CoS for subsets of models indicated by the dots.

c. Cumulative distribution of normalized eQTL slope $|\beta|$ at whole blood QTL-GWAS CoS (GWAS $p < 5.7*10^{-9}$) lead variants for joint (all genes) and single-phenotype (all genes) ColocBoost models. $|\beta|$ is the normalized eQTL slope at the lead variant. All eQTLs in the CoS contribute a $|\beta|$; sQTL effects are not shown. *p*-value from two-sided Kolmogorov-Smirnov test (*, $p < 0.05$; **, $p < 0.01$; ***, $p < 0.001$; ****, $p < 0.0001$).

d. Same as (c) but for the minimum $|\beta|$ across genes within each CoS.

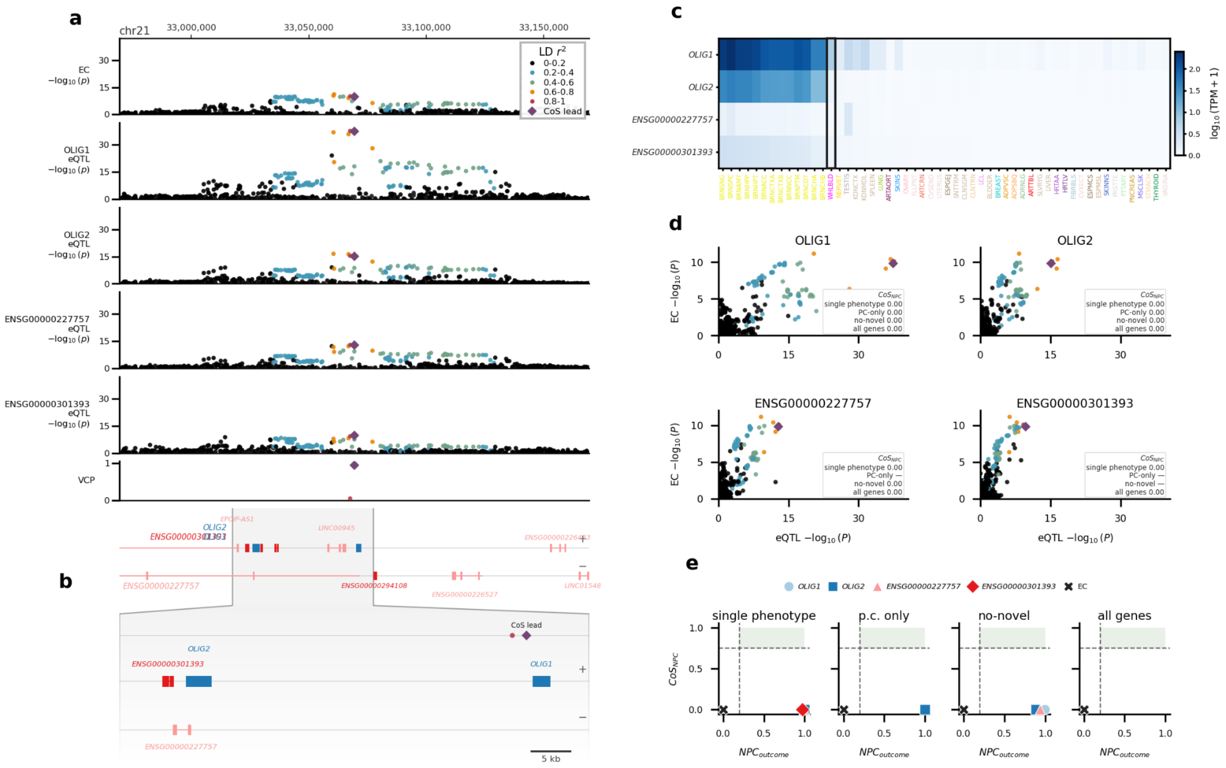


**Supplementary Figure 18 | Joint ColocBoost recovers an OLIG-locus eosinophil GWAS colocalization**

a. The $-\log_{10}$ (*p*-value) for each tested variant is plotted against its physical position on chromosome 21. The lead CoS variant is represented by a purple diamond (chr21:33069392:T:A), other variants are color-coded by their linkage disequilibrium ($r^2$) with the lead SNP according to GTEx European LD (red: $r^2 \geq 0.8$; orange: $0.6 \leq r^2 < 0.8$; green: $0.4 \leq r^2 < 0.6$; light blue: $0.2 \leq r^2 < 0.4$; dark blue: $r^2 < 0.2$). Bottom tracks show ColocBoost variant colocalization probability (VCP).

b. Gene annotations and transcript structures from GENCODE v47 in the locus window and zoomed in around the CoS lead.

c. Median expression ($\log_{10}(\text{TPM} + 1)$) of the four CoS genes in each GTEx tissue, sorted by novel lncRNA expression. Black box marks whole blood, the tissue of this colocalization.

d. LocusCompare plots of eosinophil count (EC) GWAS $-\log_{10}$ (*p*-value) versus each CoS gene’s whole blood eQTL $-\log_{10}$ (*p*-value). Inset gives CoS normalized probability of colocalization ($\text{CoS}_{\text{npc}}$) for each gene (where applicable) in a joint ColocBoost model with all genes, all genes except novel lncRNA, a protein-coding only model, and a single-phenotype model considering each eQTL one at a time. Only the joint model colocalizes ($\text{CoS}_{\text{npc}} > 0.75$).

e. $\text{CoS}_{\text{npc}}$ and $\text{NPC}_{\text{outcome}}$ for single-phenotype, protein-coding-only joint, no-novel-lncRNA joint, and all-gene joint models. Although $\text{NPC}_{\text{outcome}}$ remains high across models, indicating that ColocBoost is still mapping effects on individual phenotypes, the GWAS locus joins a multi-gene CoS with $\text{CoS}_{\text{npc}} > 0.75$ and $\text{NPC}_{\text{outcome}} > 0.2$ only in the all-gene joint model.

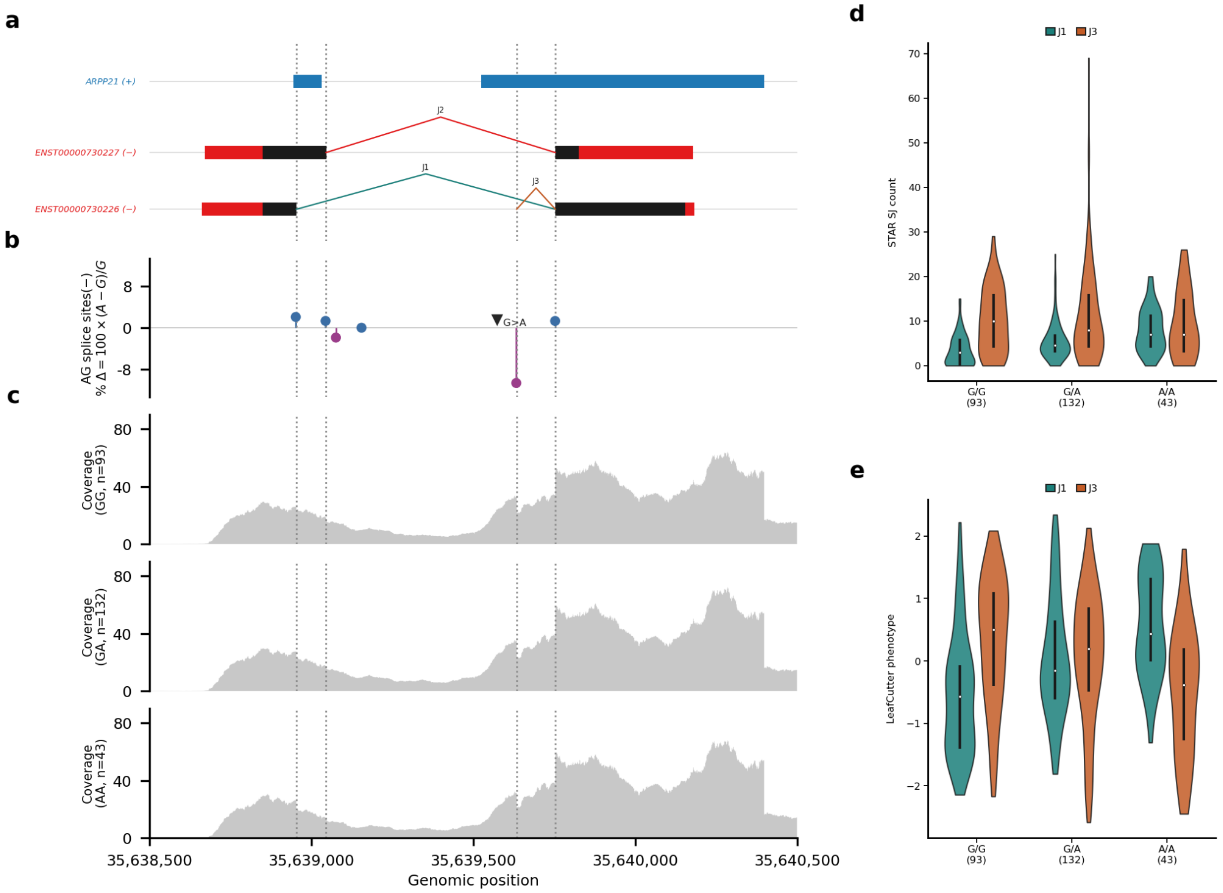


**Supplementary Figure 19 | chr3:35639573:G:A shifts ENSG00000295459 frontal cortex splicing from a cryptic to an annotated splice acceptor**

a. Transcript models (junctions J1 = annotated intron chr3:35638953:35639754:clu_37423_-; J3 = cryptic intron chr3:35639634:35639754:clu_37423_-)

b. AlphaGenome (−) strand SPLICE_SITES relative change $100\times(A-G)/G$ (positions kept only if the G score ≥ 0.01). The lead lies 61 bp from the J3 acceptor; AlphaGenome predicts a decrease at the cryptic acceptor for the A allele.

c. Frontal cortex RNA-seq coverage by genotype at CoS lead chr3:35639573:G:A (G/G, G/A, A/A).

d. STAR unique splice-junction counts for canonical acceptor J1 and cryptic acceptor J3 by genotype. The A allele increases J1 and decreases J3 usage.

e. Normalized LeafCutter intron-excision phenotypes for the same junctions by genotype.
